# Negative binomial softmax regression for Bayesian compositional differential abundance

**DOI:** 10.64898/2026.12.12.773594

**Authors:** Xiangyi Chen, Seong-Hwan Jun

## Abstract

High-throughput sequencing assays generate count vectors that are inherently compositional: given the library size, only the relative abundances of the features are identified, which makes differential abundance analysis sensitive to normalisation choices and to global shifts in the measured system. We present negative binomial softmax regression (NBSR) as a Bayesian generative model for compositional sequencing counts that combines a negative binomial likelihood with a softmax link constraining the fitted proportions to the simplex. The softmax link is algebraically equivalent to the inverse centred log-ratio (CLR) map applied to the centred linear predictor, which establishes NBSR as a count-scale log-ratio model and identifies the CLR contrast as the estimand for inference. We fit under the additive log-ratio (ALR) constraint, the convenient parameterisation for optimisation and sampling, and transform the posterior draws to CLR coordinates. NBSR models the negative binomial dispersion as a function of the fitted relative abundance, allowing it to vary across features, experimental conditions, and samples. We show that this approach provides natural regularisation for low-abundance features with many zero counts. NBSR estimates the compositional shift within every joint posterior draw, propagating its uncertainty to absolute-abundance effects. We use an efficient Gaussian-draw Laplace approximation and derive test statistics for the shift-adjusted effects from posterior sign probabilities and Benjamini–Hochberg-adjusted posterior-*z* statistics. In miRNA-calibrated simulations NBSR achieved the highest power among methods whose realised FDR stayed near the nominal level, with the lowest log-fold-change root mean square error (RMSE) at every sample size. Against Hamiltonian Monte Carlo (HMC) as the reference, the Laplace approximation preserved feature rankings and point estimates at a small fraction of the runtime, with slightly narrower posteriors at the smallest sample size. In microbiome-calibrated simulations containing feature covariance absent from every fitted model, NBSR had the highest power at matched FDR and the lowest log-fold-change RMSE. In a selective-growth experiment, NBSR recovered most of the characterised variants and made no calls against the experimental mechanism, and its results remained stable under random subsampling.

## 1 Introduction

High-throughput sequencing measures relative, not absolute, abundance: conditional on the number of reads, the counts of a sample are a composition [Aitchison, 1982, 1986, Fernandes et al., 2014]. A treatment that increases a handful of features therefore decreases the observed proportion of all the others by a common factor (Figure 1). Differential abundance methods that account for this compositionality take two broad approaches. Massively univariate methods, among them ANCOM-BC [Lin and Peddada, 2020, 2024] and LinDA [Zhou et al., 2022], apply a log-ratio transformation [Aitchison, 1986] and then fit a separate model to each feature on the transformed scale. Because sequencing counts contain zeros, and microbiome counts especially many zeros [Li, 2015], the transformation requires a pseudocount, and the results are known to be sensitive to its choice [Costea et al., 2014, Kaul et al., 2017, Silverman et al., 2020, Lubbe et al., 2021]. Multivariate approaches instead model all features jointly, so that the features are coupled by construction. ALDEx2 [Fernandes et al., 2014] sits between the two: it treats each sample’s proportion vector jointly, as a Dirichlet posterior from which it generates Monte Carlo instances, but then applies the centred log-ratio transformation to every instance, and a pseudocount of 0.5 still enters as the parameter of its Dirichlet prior.

**Figure 1.**
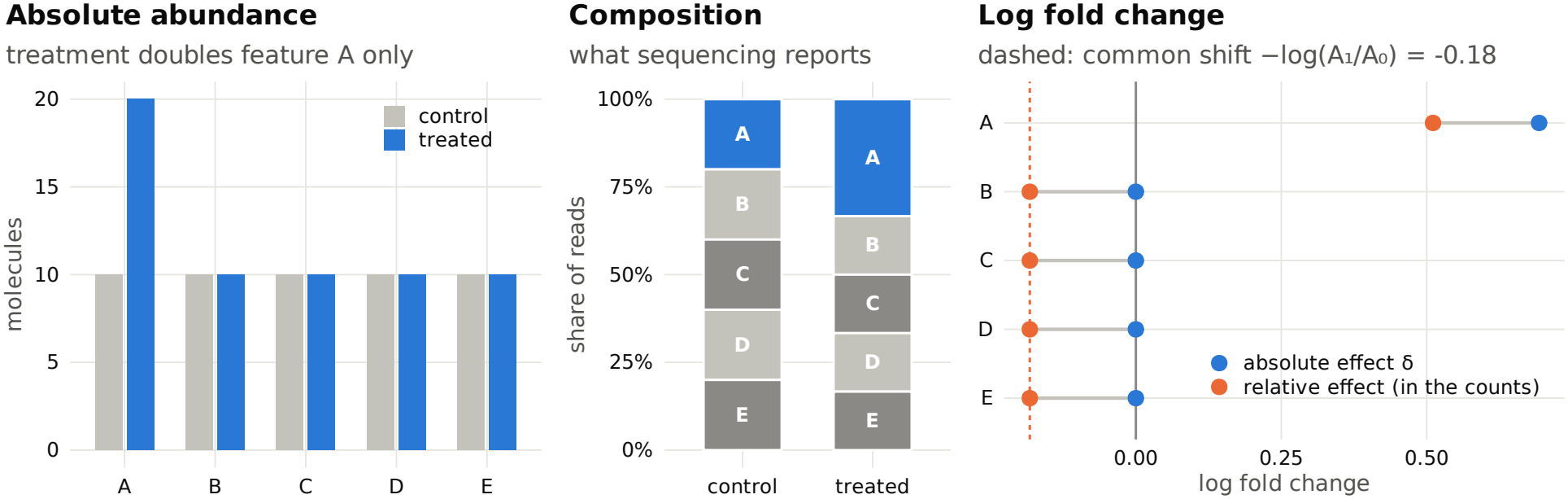
Absolute- and relative-abundance effects under compositional sampling. Treatment doubles the absolute abundance of feature A while leaving features B–E unchanged (left), but sequencing observes only the resulting composition (middle). Because total abundance increases from 50 to 60, every relative-abundance log-fold change is displaced from its absolute counterpart by the common relative-scale shift *c*_rel_ = − log(60/50) = −0.18 (right). Consequently, the unchanged features appear to decrease, and the observed increase in feature A is smaller than its absolute effect *δ*_*A*_ = log 2.

The more common multivariate construction maps covariates to a simplex-valued mean through a softmax link and assumes a multinomial likelihood with that softmax mean as the probability vector, so that the fixed total is allocated among the features [Xia et al., 2013, Silverman et al., 2022]. Because the likelihood stays on the count scale, zeros require no special treatment. However, the multinomial may be too rigid for sequencing counts: its variance is fixed by its mean, so it cannot absorb the overdispersion between biological replicates. The Dirichlet–multinomial [Holmes et al., 2012, Chen and Li, 2013] adds overdispersion, but through a single concentration parameter shared by all features, so that the degree of overdispersion cannot vary from one feature to another. Replacing the multinomial with a negative binomial likelihood meets both requirements: the softmax mean keeps the features coupled, and each feature receives its own dispersion.

Negative binomial softmax regression (NBSR) casts this construction as a covariate regression model. It was previously considered for microRNA-seq differential expression, motivated by competition among miRNAs for expression rather than by a compositional-data formulation [Jun et al., 2026]. The same basic construction appears in deep generative models for single-cell RNA sequencing: in scVI, a softmax decoder maps latent cell states to normalised gene-expression frequencies, which scale the library size in a negative-binomial likelihood with gene-specific dispersion [Lopez et al., 2018]. NBSR allows negative binomial precision to depend on the fitted relative abundance, with feature-specific deviations from that shared trend. Because the fitted composition varies with the covariates, this model allows varying dispersion across features and experimental groups. We show that this dependence serves to regularise the fitted means of low-abundance, zero-heavy features: when a large mean is proposed for an otherwise sparse feature, its precision increases, steepening a likelihood that would otherwise remain nearly flat. The model thus controls sparse features through its likelihood rather than through a pseudocount sensitivity filter or a prevalence filter [Lin and Peddada, 2024].

Relative to Jun et al. [2026], this work makes three methodological advances. First, it establishes NBSR as a count-scale log-ratio regression, deriving the relative effect of each feature as a centred log-ratio (CLR) contrast of the regression coefficients and the absolute-abundance effect by removing the compositional shift identified under a modal-null assumption (§2.2–2.3). Second, it identifies abundance-dependent precision as a source of regularisation and low empirical FDR in sparse, zero-heavy features (§2.4). Third, it replaces the delta-method Laplace analysis with draw-based posterior inference in which the compositional shift is recomputed within every draw; this allows uncertainty propagation to every inferential quantity (§3.2). A Cholesky factorisation of the Hessian supplies the Gaussian draws without matrix inversion, so a fit takes a few minutes, and validation against HMC [Neal, 2011] in §5.1 shows that the approximation is reliable.

We evaluate these advances using two domain-calibrated simulations from a Dirichlet–multinomial logistic-normal generator with exact relative- and absolute-scale fold change truths (§4). The miRNA benchmark concentrates reads in a few features and uses *n* ∈ {10, 20, 40} samples per condition, whereas the stool-calibrated microbiome benchmark preserves the observed correlation, prevalence, and library-size distributions of a more diffuse community and uses *n* ∈ {40, 80, 160, 320} (§5.1–5.2). Both benchmarks compare NBSR with published differential abundance methods, and the miRNA experiment additionally compares HMC with Laplace inference. A selective-growth experiment with 27 independently characterised variants supplies partial real-data ground truth (§5.3). On both benchmarks NBSR has the highest power at matched FDR and the lowest log-fold-change error, and the Laplace fit reproduces HMC’s performance in minutes.

## 2 Model

### 2.1 Negative binomial softmax regression

Let *i* = 1, …, *M* index samples and *j* = 1, …, *K* features, with counts *y*_*ij*_, totals *n*_*i*_ = ∑ _*j*_ *y*_*ij*_, and covariates ***x***_*i*_ ∈ ℝ^*P*^ (including an intercept). NBSR specifies,

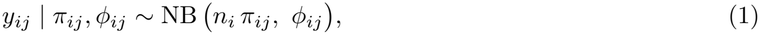

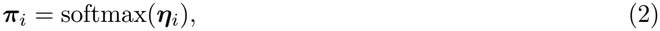

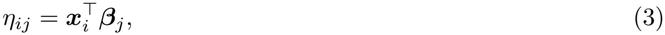

with E[*y*_*ij*_] = *µ*_*ij*_ = *n*_*i*_*π*_*ij*_ and 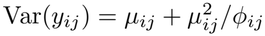. Note that *ϕ*_*ij*_ is a precision: larger values mean less extra-Poisson variability. The softmax link places ***π***_*i*_ on the simplex by construction and couples the features through the normalisation, so the composition is modelled jointly. Conditional on the observed total *n*_*i*_ and ***π***_*i*_, we use the product of the feature-wise negative binomial densities as the likelihood. Unlike a multinomial or Dirichlet–multinomial model, it does not constrain each realised count vector to sum to *n*_*i*_; the simplex constraint instead ensures that the expected counts satisfy ∑ _*j*_ E[*y*_*ij*_] = *n*_*i*_. This deliberate relaxation permits feature-specific overdispersion, but NBSR is therefore not a fixed-total sampling model.

The dispersion is modelled as

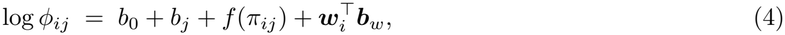

with a global offset *b*_0_, a feature offset *b*_*j*_, a dependence on the fitted proportion through *f* (*π*_*ij*_), and optional sample-level covariates ***w***_*i*_ (batch, library preparation). The function *f* carries the mean–dispersion relationship. We use *f* (*π*) = *b*_*π*_ logit(*π*) with *b*_*π*_ near one, so that precision rises with the fitted proportion. The choice of *b*_*π*_ = 1, *b*_*j*_ = 0 and *b*_0_ = log(1 + *κ*) is equivalent to the precision implied by a Dirichlet–multinomial with concentration *κ* (Appendix A.1).

The sample-level term 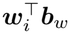 lets precision differ between samples or groups of samples. With ***w***_*i*_ the centred one-hot indicator of sample *i* it becomes 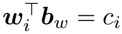, one offset per sample shared by the log-precisions of all *K* features; every count of the sample informs *c*_*i*_, so the offsets are cheaply identified although there is one per sample. We demonstrate their use on the microbiome benchmark, where within-group heterogeneity among samples is pronounced (§5.2, Appendix A.1). Note that setting *b*_*π*_ = 0 and ***w***_*i*_ = **0** reduces (4) to a feature-specific dispersion log *ϕ*_*ij*_ = *b*_0_ + *b*_*j*_, which with an empirical Bayes mean–dispersion trend prior recovers the per-feature dispersion modelling of DESeq2 [Love et al., 2014].

### 2.2 The log-ratio reading

We review ALR and CLR coordinates in Appendix A.2; briefly, ALR takes log ratios against a reference feature, whereas CLR takes them against the geometric mean of all features. Writing 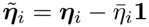 for the mean-centred predictor and 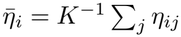, we have

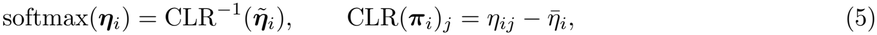

by the invariance of softmax to a common shift and its equivalence to the inverse CLR on the zero-sum subspace (Appendix A.2) [Aitchison and Shen, 1980, Aitchison, 1986]. Thus NBSR is a count-scale log-ratio regression: the identifiable part of the linear predictor is the CLR of the fitted composition, and because the likelihood remains on the count scale, observed zeros require neither logarithms nor a pseudocount. The softmax is invariant to adding the same vector to every ***β***_*j*_, so without a constraint the parameters are not identified. We fit under the ALR constraint ***β***_*K*_ = **0**, which leaves *K* − 1 unconstrained coefficient vectors, the standard parameterisation of multinomial logistic regression and the convenient one for optimisation and sampling; log-ratio coordinates are also preferable to direct simplex coordinates for MAP estimation and Laplace approximation [MacKay, 1998]. The ALR constraint and the CLR constraint ∑ _*j*_ ***β***_*j*_ = **0** are two coordinate systems for the same mean model (Appendix A.2), and the CLR coefficients are the ALR coefficients centred across features,

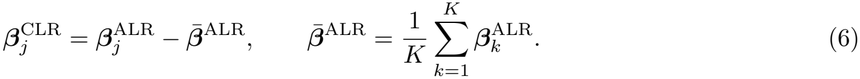

We fit in ALR coordinates and report in CLR coordinates, applying (6) to every posterior draw. For a binary condition (e.g., treatment vs control or diseased vs healthy) entered as covariate *x*_*ip*_ ∈ {0, 1} with coefficient *β*_*jp*_, the *p*th entry of ***β***_*j*_, the reference-free contrast is

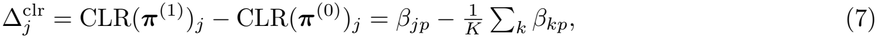

the change of feature *j* relative to the geometric mean of the composition.

### 2.3 Absolute-abundance effects and the compositional shift

Suppose feature *j* has abundance *a*_*j*_(*g*) under condition *g*—for example, molecules per cell or organisms per unit volume—and that *π*_*j*_(*g*) = *a*_*j*_(*g*)/*A*(*g*) with *A*(*g*) = ∑ _*k*_ *a*_*k*_(*g*). We call *a*_*j*_(*g*) the (latent) absolute abundance to distinguish it from relative abundance and from observed counts; sequencing does not measure it, since the counts identify only the composition ***π***(*g*) and not the total *A*(*g*) (Figure 1).

#### Definition 1

(Compositional shift). For a contrast between two conditions, let *δ*_*j*_ denote the absolute-abundance log-fold change of feature *j* and let 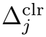 denote its identifiable CLR effect. The *CLR compositional shift* is the common scalar *c*_CLR_ satisfying 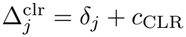 for every feature *j*.

Consider a pairwise comparison between conditions *g* = 0 and *g* = 1. A relative ratio is given by

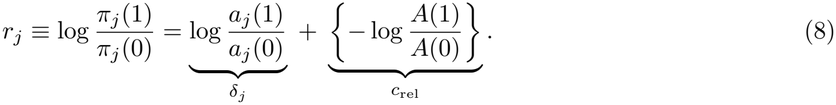

The scientific target is *δ*_*j*_ = log{*a*_*j*_(1)/*a*_*j*_(0)}, while the sequencing counts carry information only about *r*_*j*_.

The unobserved total-abundance term is common to every feature and cancels under centring:

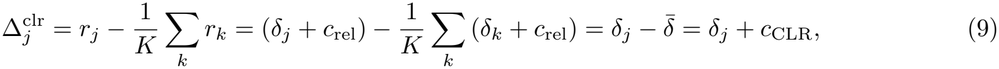

therefore, 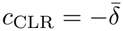. The composition identifies 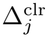 but cannot separate *c*_CLR_ from *δ*_*j*_ without external scale information or an additional structural assumption. Following Zhou et al. [2022], we assume that differential effects are sparse, formalised by requiring the across-feature distribution of absolute effects to have a unique mode at zero:

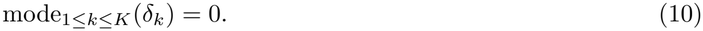

Exact sparsity, under which the unchanged features have *δ*_*k*_ = 0 and form the largest group, is sufficient for Eq. (10) but not necessary: the mode is also zero when the unchanged features scatter near zero without being exactly zero, provided they remain the densest group. Because the mode is translation equivariant, Eqs. (9) and (10) imply

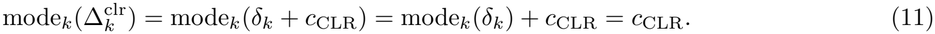

Thus the mode identifies the CLR compositional shift because the unchanged effects form the modal component. Following LinDA [Zhou et al., 2022], we estimate the mode of the CLR effects by kernel density estimation and define our estimator:

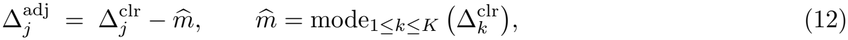

where 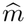 estimates *c*_CLR_ and 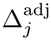 estimates the target *δ*_*j*_. ANCOM-BC uses an analogous sparsity-based correction, estimating a common bias as the centre of the null component of a three-component Gaussian mixture fitted by EM [Lin and Peddada, 2020].

Because 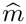 is estimated from the joint vector of feature effects, the variance of the adjusted effect is

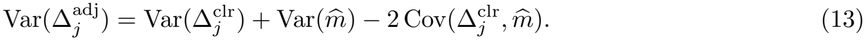

LinDA argues that the latter two terms are negligible in the limit of many features and many samples, since the mode pools information across all features [Zhou et al., 2022], while the delta-method analysis of the original NBSR fit likewise treated 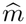 as fixed after point estimation [Jun et al., 2026]. The variance of 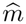 and its covariance with 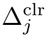 are difficult to estimate because the mode is a non-smooth function of all feature effects and is correlated with each effect it corrects. We instead recompute 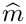 within every posterior draw, which propagates both its variance and its covariance with 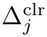 directly to the posterior of 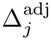.

### 2.4 Abundance-dependent dispersion regularises sparse features

The dispersion model in Eq. (4) lets precision move with the fitted composition and thereby regularises sparse, low-abundance features. Such features are often zero-heavy, yet because *µ*_*ij*_ = *n*_*i*_*π*_*ij*_, a large library can produce occasional large counts even when the underlying proportion is small.

With an ordinary negative binomial likelihood, *ϕ* is held constant as the fitted mean varies. For an observed zero,

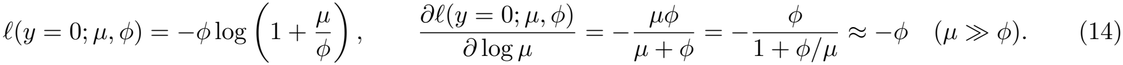

Thus, when *ϕ* is small, increasing log *µ* by Δ reduces the log likelihood by only about *ϕ*Δ per zero. Across samples, many zeros may therefore provide only a weak counterweight to occasional large counts that pull the fitted mean upward (Figure 2).

**Figure 2.**
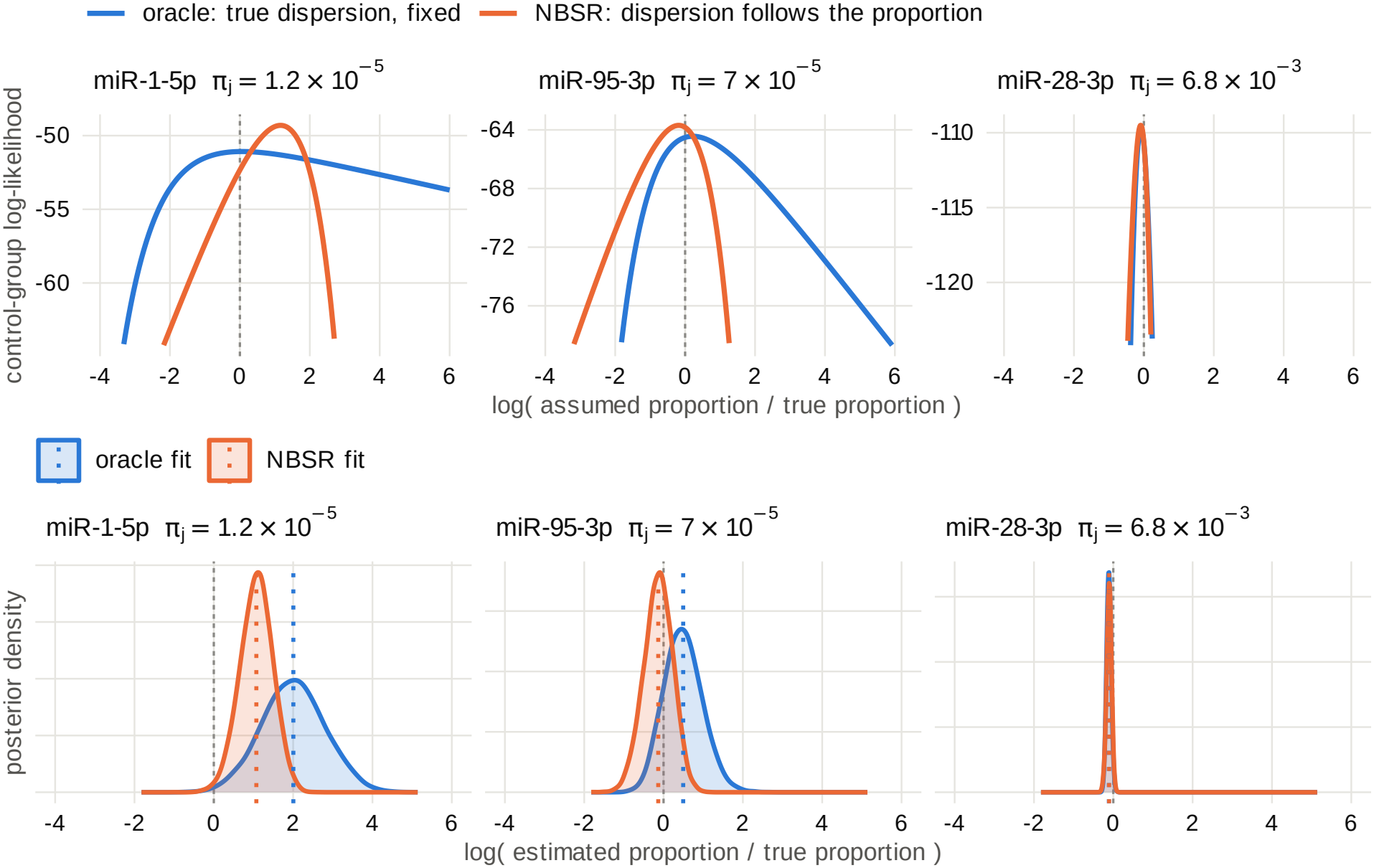
Abundance-dependent dispersion regularisation for three null miRNAs from one benchmark replicate with 10 control samples. Top: control-group log-likelihood as each miRNA’s assumed proportion varies; bottom: posterior proportions under the oracle-dispersion and NBSR fits. Dashed lines mark the truth and dotted lines mark posterior means.

The abundance-dependent dispersion changes this behaviour. Let 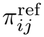 be a reference proportion and consider the path 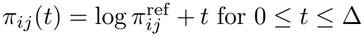, with the other dispersion predictors held fixed. For a low-abundance feature, logit{*π*_*ij*_(*t*)} ≈ log *π*_*ij*_(*t*); hence, when *b*_*π*_ ≈ 1, 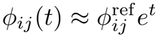, while 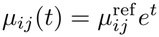exactly. Their ratio therefore remains approximately constant. For an observed zero,

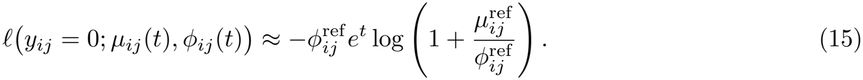

Because this expression is proportional to −*e*^*t*^, the log-likelihood loss from *t* = 0 to *t* = Δ grows as *e*^Δ^ − 1, rather than approximately as *ϕ*Δ under fixed precision. The coupling therefore steepens an otherwise shallow likelihood and prevents occasional large counts from pulling the fitted mean of a sparse feature arbitrarily upward. Figure 2 illustrates this mechanism, and Appendix A.4 gives the exact calculations.

## 3 Inference

### 3.1 Posterior sampling and the per-draw estimand

We complete the model specification with priors 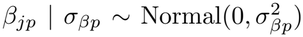 for *j < K*, under the ALR identifiability constraint ***β***_*K*_ = **0**; the scales *σ*_*βp*_ used in each experiment are reported alongside its results. For the dispersion model, *b*_0_ ~ Normal(0, 1^2^), 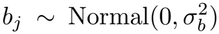, and *σ*_*b*_ ~ Normal^+^(0, 0.5^2^). With *f* (*π*) = *b*_*π*_ logit(*π*), we set *b*_*π*_ ~ Normal(1, 0.1^2^), motivated by viewing each sample’s composition ***p***_*i*_ as a Dirichlet draw with mean ***π***_*i*_ (Appendix A.1).

As an empirical-Bayes alternative to fixed scales, we first fit the model under a diffuse prior, *σ*_*βp*_ = 10, by the Laplace approximation described below (§3.2), then set a separate *σ*_*βp*_ for each *p* by matching the upper tail of a zero-centred normal to the precision-weighted 0.95 quantile of 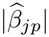 across features, as in DESeq2 [Love et al., 2014], and hold the resulting scales fixed in the final fit.

We sample the posterior in Stan [Carpenter et al., 2017] with the no-U-turn sampler [Hoffman and Gelman, 2014]. The estimand is then computed *per draw* : for draw *s*,

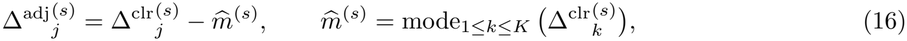

with the mode of a Gaussian kernel density estimate. The posterior of 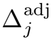 is the empirical distribution of 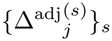. It propagates the uncertainty in the regression coefficients and the dispersion parameters to the shift and 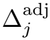.

### 3.2 Laplace approximation

The inference procedure developed by Jun et al. [2026] approximates the posterior of the regression coefficients by 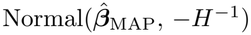, where *H* is the Hessian of the log posterior over ***β*** at the mode with the dispersion parameters held at their modal values, and obtains the standard error of a function of ***β*** by the delta method. For the CLR contrast of (7), which is linear in ***β***, this is exact within the Gaussian:

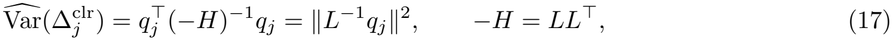

where 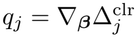 is constant and *L* is the Cholesky factor of −*H* (Appendix A.3). Our primary inferential quantity is 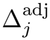 in Eq. (12), which involves estimating the mode of 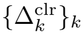 and is not a differentiable function of ***β***. The approach in Jun et al. [2026] was to treat 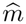 as a constant and therefore report only 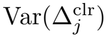, omitting the latter two terms in the variance decomposition (13). Here, we instead draw from the Gaussian,

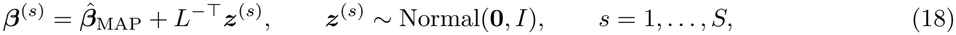

and compute Eq (16) for each draw, which restores both variance terms within the Gaussian approximation. For null and low-abundance features, the variance of the shift and its covariance with the feature effect largely cancel, so treating the shift as fixed understates the resulting variance by only about 1%. The discrepancy increases to 6–8% for medium-abundance and 13–22% for high-abundance perturbed features; Appendix C.1 gives the full decomposition (Table S3).

Computationally, −*H* has dimension (*K* − 1)*P* and is never inverted: the one factorisation serves both (17) and (18), each draw costing a single triangular solve [Nocedal and Wright, 2006, Appendix A]. The gradient and Hessian follow the derivation in the supplement of Jun et al. [2026] and are evaluated in matrix form in PyTorch [Paszke et al., 2019], so that a fit takes minutes against hours for HMC. Its remaining errors are the Gaussian shape of the approximation and the dispersion parameters being held at their modal values rather than integrated over; the treatment of the shift is the same as in the sampler. We evaluate this procedure against the gold standard HMC sampler in §5.1.

### 3.3 Test statistics and multiple-testing rules

We consider three quantities for ranking and testing feature *j*. First, the posterior draws give the sign probability and local false sign rate (lfsr) [Stephens, 2017],

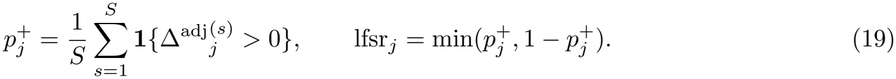

The lfsr is the posterior probability that the reported sign is wrong, a direct per-feature reading of the evidence for a direction. We report it with a fixed threshold, lfsr_*j*_ ≤ 10^*−*3^, chosen against the looser thresholds of interval exclusion and lfsr_*j*_ ≤ 10^*−*2^ (Appendix C.2, Table S4).

Second, the per-draw estimand gives a posterior-*z* Wald statistic,

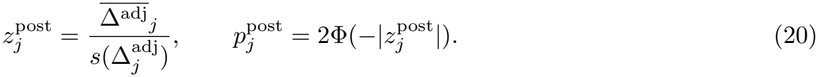

Here Φ denotes the standard normal distribution function, and 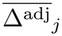 and 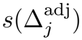 are the posterior mean and standard deviation of 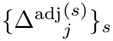. This statistic incorporates uncertainty in the estimated compositional shift and its covariance with the estimated feature effect, whether the draws come from HMC or the Gaussian Laplace approximation. If the marginal posterior of 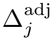 is normal, then 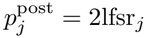; otherwise, the lfsr retains the posterior shape whereas the posterior-*z* statistic uses only its first two moments.

Third, the delta-method Wald statistic used by Jun et al. [2026] is

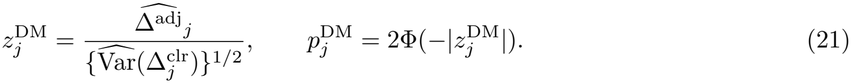

Here 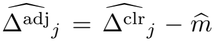, but the standard error treats 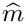 as fixed and therefore omits its variance and covariance with 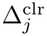.

We apply the Benjamini–Hochberg procedure [Benjamini and Hochberg, 1995] at *α* = 0.05 separately to 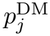 and 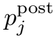, while applying the fixed lfsr threshold directly. We assess the empirical FDR of all three rules in the experiments.

## 4 Simulation design

We evaluate NBSR with a Dirichlet–multinomial logistic-normal (DM-LN) generator that spans simulation models used for compositional sequencing data. For sample *i* in condition *g*_*i*_ ∈ {0, 1}, let 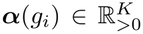 be an unnormalised abundance vector calibrated to real data from each application domain, with total *κ*(*g*) = ∑_*j*_ *α*_*j*_(*g*). With Σ a *K* × *K* covariance matrix, generate

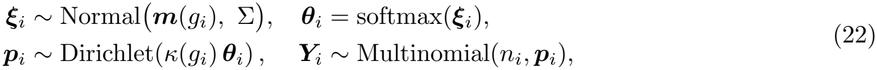

with 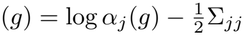, so that the unnormalised latent abundance exp(*ξ*_*ij*_) has mean E[exp(*ξ*_*ij*_)] = *α*_*j*_(*g*_*i*_). The three layers are a logistic-normal composition, Dirichlet variation around it, and multinomial sampling: Σ introduces cross-feature covariance, while *κ*(*g*) controls variation in the Dirichlet layer.

Condition effects are imposed on the absolute abundances, 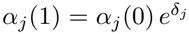. The generator therefore realises the construction of §2.3: ***α***(*g*) corresponds to the absolute-abundance vector ***a***(*g*), and its total *κ*(*g*) = ∑_*j*_ *α*_*j*_(*g*) corresponds to *A*(*g*). Normalising these means gives the target composition *π*_*j*_(*g*) = *α*_*j*_(*g*)/*κ*(*g*), for which the three quantities of Eq. (8) are known exactly:

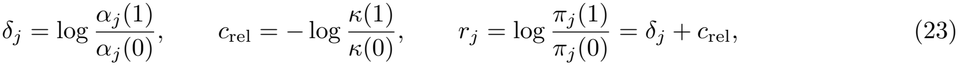

so the imposed *δ*_*j*_ are the absolute-abundance targets, *r*_*j*_ is the relative-scale truth, and *c*_rel_ is the relative-scale shift. Setting Σ = **0** recovers the Dirichlet–multinomial generator of Jun et al. [2026]; as *κ* → ∞ at fixed relative abundances and Σ, the model approaches the multinomial logistic-normal construction used by pibble/fido and in LinDA’s log-normal simulations [Silverman et al., 2022, Zhou et al., 2022]. Appendix B also explains the conditional connection to the Poisson-lognormal simulations used to evaluate ANCOM-BC2 [Lin and Peddada, 2024]. Each setting has 20 replicates; Appendix B gives the domain calibrations, perturbation schemes, and generator validation.

## 5 Results

### 5.1 miRNA benchmark: posterior inference and method comparison

Following Jun et al. [2026], the baseline unnormalised abundance vector ***α***(0) is the Dirichlet concentration vector estimated for 596 miRNAs from CD4^+^ T-lymphocyte samples in the microRNAome data [McCall et al., 2017]. The LOW, MED, and HIGH regimes perturb 20, 10, and 5 features selected according to baseline abundance, respectively, setting 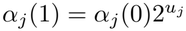 with *u*_*j*_ drawn uniformly from [0.5, 5], [0.25, 2.5], and [0.125, 1.25]; all other features have *u*_*j*_ = 0. The corresponding natural-log absolute effect used as the ground truth is *δ*_*j*_ = *u*_*j*_ log 2. We vary sequencing depth and sample size *n* ∈ {10, 20, 40} per condition.

Table 1 reports NBSR fitted with prior scale 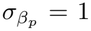 for all covariates *p* and the compositional shift estimated from the whole feature panel, under two fits, HMC and the Laplace approximation, each called by the fixed rule lfsr ≤ 10^*−*3^ and by the posterior-*z* rule with Benjamini–Hochberg. The Laplace fit is also called by the delta-method statistic of Jun et al. [2026]. Within each fit the rules have the same power to within one point and differ only in false discoveries.

**Table 1:**
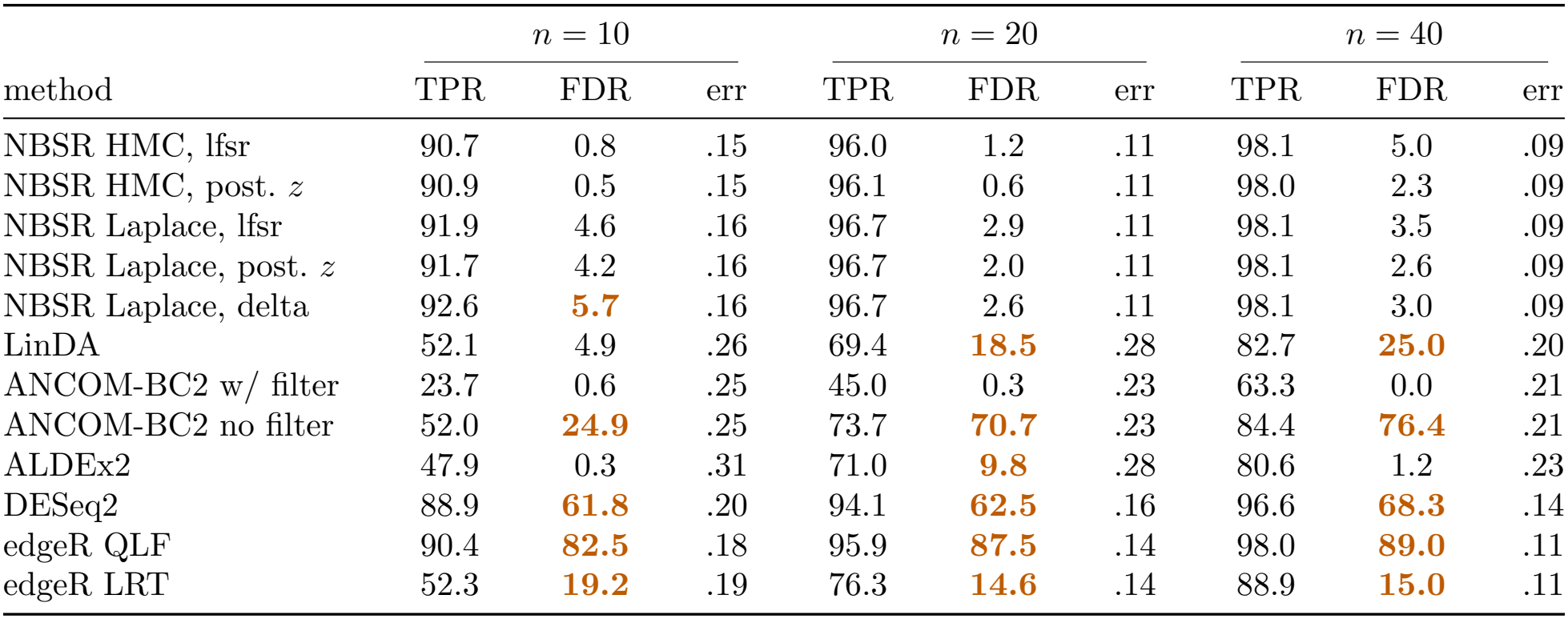
MiRNA benchmark pooled over 60 replicates at each sample size. TPR, realised FDR (%), and RMSE of the estimated log fold change against ground truth over the perturbed features. Orange marks FDR above 5%.

|  | *n* = 10 |  |  | *n* = 20 |  |  | *n* = 40 |  |  |
| method | TPR | FDR | err | TPR | FDR | err | TPR | FDR | err |
|---|---|---|---|---|---|---|---|---|---|
| NBSR HMC, lfsr | 90.7 | 0.8 | .15 | 96.0 | 1.2 | .11 | 98.1 | 5.0 | .09 |
| NBSR HMC, post. *z* | 90.9 | 0.5 | .15 | 96.1 | 0.6 | .11 | 98.0 | 2.3 | .09 |
| NBSR Laplace, lfsr | 91.9 | 4.6 | .16 | 96.7 | 2.9 | .11 | 98.1 | 3.5 | .09 |
| NBSR Laplace, post. *z* | 91.7 | 4.2 | .16 | 96.7 | 2.0 | .11 | 98.1 | 2.6 | .09 |
| NBSR Laplace, delta | 92.6 | **5.7** | .16 | 96.7 | 2.6 | .11 | 98.1 | 3.0 | .09 |
| LinDA | 52.1 | 4.9 | .26 | 69.4 | **18.5** | .28 | 82.7 | **25.0** | .20 |
| ANCOM-BC2 w/ filter | 23.7 | 0.6 | .25 | 45.0 | 0.3 | .23 | 63.3 | 0.0 | .21 |
| ANCOM-BC2 no filter | 52.0 | **24.9** | .25 | 73.7 | **70.7** | .23 | 84.4 | **76.4** | .21 |
| ALDEx2 | 47.9 | 0.3 | .31 | 71.0 | **9.8** | .28 | 80.6 | 1.2 | .23 |
| DESeq2 | 88.9 | **61.8** | .20 | 94.1 | **62.5** | .16 | 96.6 | **68.3** | .14 |
| edgeR QLF | 90.4 | **82.5** | .18 | 95.9 | **87.5** | .14 | 98.0 | **89.0** | .11 |
| edgeR LRT | 52.3 | **19.2** | .19 | 76.3 | **14.6** | .14 | 88.9 | **15.0** | .11 |

At *n* = 10, the Laplace approximation had similar power to HMC (91.9% versus 90.7%) but a higher realised FDR (4.6% versus 0.8%) and lower perturbed-feature coverage (93.1% versus 97.1%; Table S2). The Laplace posterior variance of a perturbed feature was 0.90, 0.83 and 0.79 of HMC’s in the HIGH, MED and LOW settings (Table S3), which accounts for the higher FDR and the lower coverage. By *n* = 40, the two fits had the same power and similar calibration, and at every *n* they agreed on point estimates and feature rankings (Table 1, Figure 3). A Laplace fit took about two minutes on one core; HMC took approximately 50, 132, and 345 minutes on four cores at *n* = 10, 20, 40.

**Figure 3.**
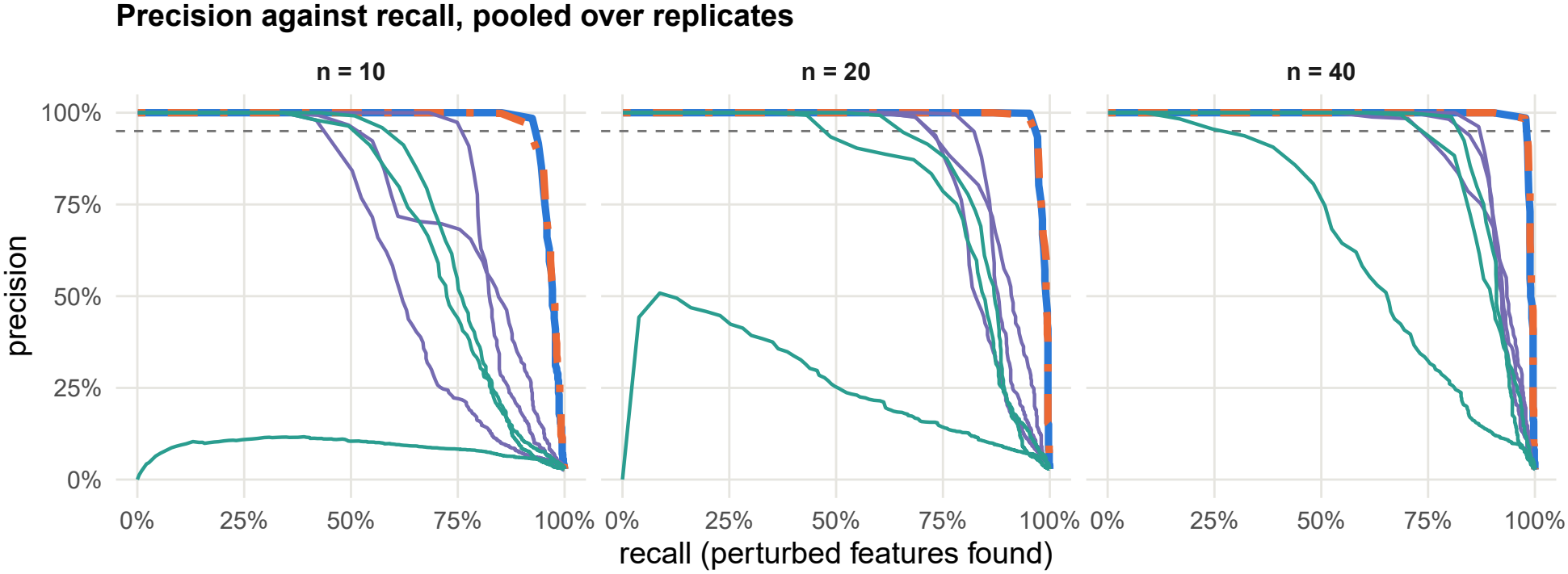
Precision–recall curves for the miRNA benchmark, pooled over 60 replicates at each sample size. NBSR under HMC is blue and solid, and under Laplace is orange and dot–dashed; the count-based methods are purple and the compositional methods are teal. Curves rank features by each method’s test statistic.

NBSR exhibited a combination of high power with a low false discovery rate, whereas ALDEx2 and ANCOM-BC2 under its sensitivity filter traded power for low FDR, and ANCOM-BC2 without the filter and count-based methods DESeq2 and edgeR [Robinson et al., 2010] produced many false discoveries. The FDR of ALDEx2 and LinDA at *n* = 20 is dominated by a single replicate in which four treated samples were sequenced to fewer than half a million reads, with 50–60% zero counts: that replicate holds 53 of ALDEx2’s 54 and 78 of LinDA’s 110 false discoveries at that sample size, while NBSR made no false call in it. NBSR’s root mean squared error (RMSE) for estimated natural-log fold changes against ground truth was the lowest at every *n*; the count-based methods came next (0.11–0.20) and the compositional methods were at 0.20–0.31.

ANCOM-BC2 w/ filter was evaluated at its recommended defaults, including its 10% prevalence cut and its pseudocount-sensitivity filter, which trades power for robustness to the pseudocount and here removed some truly perturbed features; calls before the filter are the no-filter row in Table 1. Figure 3 shows precision–recall curves for NBSR and every published method, each ordering features by its own test statistic; ANCOM-BC2’s curve, which does not involve its sensitivity filter, is the weakest by a wide margin. At *n* = 10, NBSR recovers 92% of the perturbed features at 95% precision under HMC and 91% under Laplace, compared with 75% for the best published method, and the separation is retained as the sample size increases.

### 5.2 Microbiome benchmark: comparison under misspecification

The microbiome benchmark estimates covariance (Σ ≠ **0**) and prevalence from the 172 healthy stool samples of Baxter et al. [2016], aggregated to 249 genera. The three regimes perturb genera across the abundance range: 25 upward (ALL25), 50 upward (ALL50), or 25 upward and 25 downward (BAL50). Its greater between-sample variability motivates *n* ∈ {40, 80, 160, 320} per condition. As between-genus covariance is absent from every fitted model, including NBSR, this benchmark tests all methods under model misspecification. NBSR is fitted here with the per-sample dispersion offsets *c*_*i*_ of (4), which let precision differ between samples; Appendix C.3 reports the same benchmark without them. The prior scales are *σ*_*βp*_ = 10 on the intercept row and 1 on the treatment row.

Table 2 reports power, realised FDR and log-fold-change RMSE under each method’s stated decision rule, on every genus of the panel for ALL50. NBSR’s power increased from 17–18% at *n* = 40 to 83–88% at *n* = 320, and the lfsr and posterior-*z* rules kept the realised FDR at or below 3.3% at every sample size, whereas the delta-method statistic with the compositional shift held fixed, gained 1–9 points of power at an FDR of 3.6–6.8% because the omitted variance of the shift makes its standard error too small (Appendix C.1). LinDA had slightly greater power at *n* = 40 but reached an FDR of 16% in ALL50 at *n* = 320, whereas ALDEx2 was less powerful and generally more conservative. At a common realised FDR of 0.05, NBSR’s best rule had the highest power at every sample size in every setting (Table S6). ANCOM-BC2 exposes the cost of the pseudocount: without its sensitivity filter its FDR was high; the filter, which withdraws any call whose significance changes with the pseudocount, restored control but discarded true positives along with the false ones. A genus whose evidence lies in its zeros is exactly the genus whose log ratio depends on the pseudocount, and that is the case the dispersion model of Section 2.4 handles without a filter. On a label-permutation null built from two real stool studies, NBSR, LinDA and ALDEx2 made almost no calls whereas edgeR made many (Table S8). Across all settings and sample sizes NBSR had the lowest fold-change RMSE; the full grid of results is in Appendix C.3.

**Table 2:**
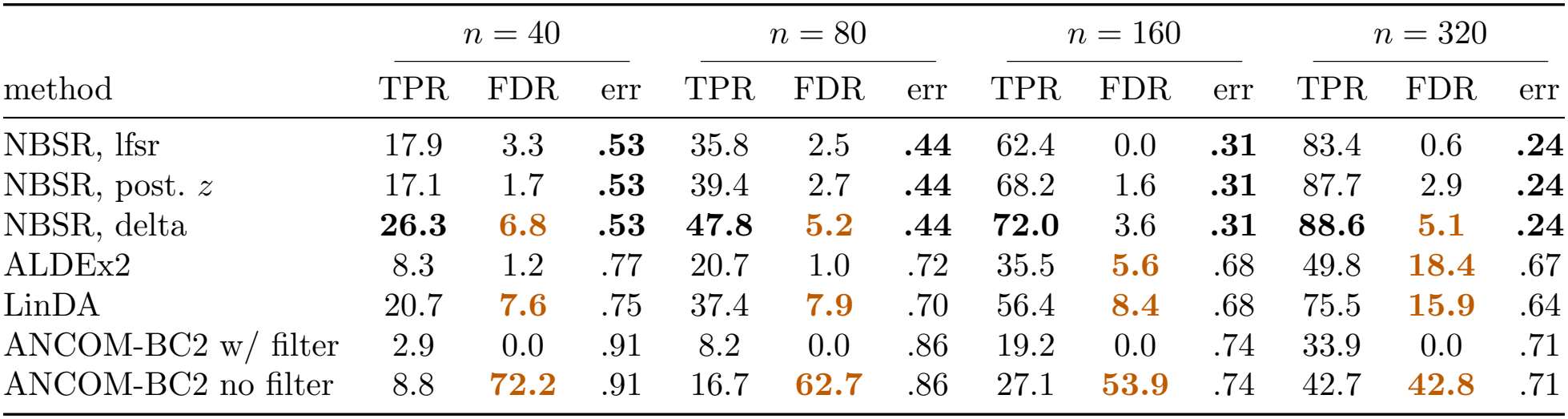
Microbiome benchmark (ALL50), pooled over 20 replicates: TPR and realised FDR (%), and log-fold-change RMSE (err). NBSR is the Laplace fit with the per-sample dispersion offsets *c*_*i*_ of (4). Orange marks FDR above 5%; bold marks the highest TPR and the lowest error at each sample size.

|  | *n* = 40 |  |  | *n* = 80 |  |  | *n* = 160 |  |  | *n* = 320 |  |  |
| method | TPR | FDR | err | TPR | FDR | err | TPR | FDR | err | TPR | FDR | err |
|---|---|---|---|---|---|---|---|---|---|---|---|---|
| NBSR, lfsr | 17.9 | 3.3 | **.53** | 35.8 | 2.5 | **.44** | 62.4 | 0.0 | **.31** | 83.4 | 0.6 | **.24** |
| NBSR, post. *z* | 17.1 | 1.7 | **.53** | 39.4 | 2.7 | **.44** | 68.2 | 1.6 | **.31** | 87.7 | 2.9 | **.24** |
| NBSR, delta | **26.3** | **6.8** | **.53** | **47.8** | **5.2** | **.44** | **72.0** | 3.6 | **.31** | **88.6** | **5.1** | **.24** |
| ALDEx2 | 8.3 | 1.2 | .77 | 20.7 | 1.0 | .72 | 35.5 | **5.6** | .68 | 49.8 | **18.4** | .67 |
| LinDA | 20.7 | **7.6** | .75 | 37.4 | **7.9** | .70 | 56.4 | **8.4** | .68 | 75.5 | **15.9** | .64 |
| ANCOM-BC2 w/ filter | 2.9 | 0.0 | .91 | 8.2 | 0.0 | .86 | 19.2 | 0.0 | .74 | 33.9 | 0.0 | .71 |
| ANCOM-BC2 no filter | 8.8 | **72.2** | .91 | 16.7 | **62.7** | .86 | 27.1 | **53.9** | .74 | 42.7 | **42.8** | .71 |

### 5.3 SELEX experiment

The `selex` data come from a selective-growth experiment whose direction of change is known by design [Fernandes et al., 2014]. In the original experiment, McMurrough et al. [2014] randomised four positions of the homing endonuclease I-LtrI and sequenced 1,600 variants in seven selected and seven non-selected samples. An active variant removes a toxin-bearing plasmid and allows its host cell to continue growing, whereas a cell carrying an inactive variant stops dividing; because selection can only restore growth relative to this inactive baseline, a down call contradicts the experimental mechanism. McMurrough et al. [2014] characterised 27 variants individually, and following Nixon et al. [2025] we use these validation results as partial ground-truth labels.

We fitted NBSR by Laplace with empirical-Bayes prior scales and report all three decision rules. To assess robustness to sampling variation, we repeated the comparison on 20 random subsets formed by selecting five of the seven samples from each condition. Across the three NBSR decision rules, the mean number of characterised variants called in the subsets stayed close to the full-data result, and no down calls were made in either analysis (Table 3). ALDEx2 also made no down calls but lost sensitivity, whereas LinDA made hundreds of contradictory down calls and the count-based methods DESeq2 and both edgeR tests more than 1,000 down calls: when a few variants grow, the proportion of every other variant falls, and a method that does not account for composition interprets that fall as a decrease. The delta-method rule was the most sensitive of NBSR’s rules but also made the most up calls among the uncharacterised variants.

**Table 3:** SELEX results on the full data and averaged over 20 random five-sample-per-condition subsets. Columns report calls among the 27 characterised variants and by direction among the other 1,573 variants; down calls contradict the experimental mechanism.

|  | 7 + 7 samples |  |  | 5 + 5, mean of 20 subsets |  |  |
| method | of the 27 | others up | others down | of the 27 | others up | others down |
|---|---|---|---|---|---|---|
| NBSR, lfsr ≤ 10<sup>−3</sup> | 22 | 183 | 0 | 22.2 | 159.8 | 0.0 |
| NBSR, posterior-*z* | 23 | 198 | 0 | 22.5 | 171.6 | 0.0 |
| NBSR, delta method | 25 | 324 | 0 | 24.6 | 305.1 | 0.0 |
| LinDA | 22 | 355 | 382 | 20.6 | 308.7 | 324.9 |
| ALDEx2 | 18 | 52 | 0 | 11.4 | 28.3 | 0.0 |
| ANCOM-BC2 | 9 | 10 | 3 | 6.7 | 6.4 | 2.0 |
| DESeq2 | 25 | 34 | 1,448 | 21.4 | 36.0 | 1,335.0 |
| edgeR QLF | 23 | 107 | 1,167 | 22.6 | 90.8 | 1,062.5 |
| edgeR LRT | 27 | 124 | 1,219 | 24.4 | 110.0 | 1,117.7 |

## 6 Discussion

NBSR models compositional sequencing counts directly, combining a softmax mean with feature-specific negative binomial dispersion so that zeros require neither transformation nor a pseudocount. Its formulation provides two practical gains: abundance-dependent precision regularises sparse, zero-heavy features, and recomputing the compositional shift in every posterior draw propagates its uncertainty to the absolute-abundance effects. A Gaussian-draw Laplace approximation largely reproduces HMC rankings and point estimates at a fraction of the computational cost, although it understates uncertainty at the smallest sample size. Across both benchmarks NBSR provided the strongest power–FDR trade-off and the most accurate fold changes, and in the SELEX experiment it made no down calls, consistent with the experimental mechanism.

Three limitations motivate further work. The microbiome generator contains feature covariance absent from every fitted model, motivating a latent-factor extension to estimate covariance for improved calibration and power. Estimation of the compositional shift rests on the modal-null sparsity assumption, that the unchanged features form the densest group of absolute effects. A systematic study of where the assumption holds across perturbation patterns, feature counts and sample sizes, and of how the estimator behaves when it does not, is left for future work, as is the use of external scale information, such as spike-in controls. Finally, under a continuous prior the sign probability is informative for individual features and for ranking but does not provide calibrated Bayesian FDR for exact nulls, which is a natural next step. The NBSR implementation is available on Github: https://github.com/junseonghwan/nbsr.

## Acknowledgements

We gratefully acknowledge use of the research computing resources of the Empire AI Consortium, Inc. [Bloom et al., 2025], with support from Empire State Development of the State of New York, the Simons Foundation, and the Secunda Family Foundation.

## A Details on model and inference

### A.1 Derivation of the abundance-dependent precision

For sample *i*, NBSR models the composition ***π***_*i*_ as a fixed function of the covariates ***x***_*i*_ and places between-sample variability into the precision *ϕ*_*ij*_ of feature *j*. This section motivates (4) by matching the first two moments of Poisson counts with a Dirichlet-distributed latent composition to those of a negative binomial.

#### Precision as a biological coefficient of variation

A negative binomial count with mean *µ* and precision *ϕ* has variance *µ* + *µ*^2^/*ϕ*, so its squared coefficient of variation decomposes as

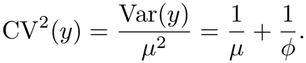

The first term is Poisson sampling noise, which vanishes as *µ* grows; the second does not depend on *µ* and is the relative variability of the underlying abundance between replicate samples. McCarthy et al. [2012] call the square root of this second term the biological coefficient of variation; their dispersion parameter is our 1/*ϕ*. The decomposition is a property of mixed Poisson counts in general. If *y* | *λ* ~ Poisson(*λ*) with *λ* random, the law of total variance gives Var(*y*) = E[*λ*] + Var(*λ*). A negative binomial with mean *µ* = E[*λ*] and precision *ϕ* has variance *µ* + *µ*^2^/*ϕ*, so equating this to the Poisson-mixture variance gives

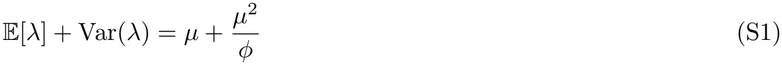

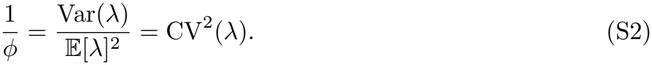

Gamma mixing gives the negative binomial exactly; for other mixing distributions with finite variance, this choice of *ϕ* matches the first two moments of the marginal count distribution.

#### A random composition

To give *ϕ*_*ij*_ a concrete form, view the composition from which the counts of sample *i* are drawn as random: ***p***_*i*_ ~ *F* (***α***_*i*_), where *F* is a distribution on the simplex with parameter ***α***_*i*_. The population composition is the mean of this distribution, ***π***_*i*_ = E[***p***_*i*_], and it is ***π***_*i*_ that NBSR models through the softmax. Treating the observed library size *n*_*i*_ as a fixed exposure, consider the conditional Poisson model *y*_*ij*_ | *p*_*ij*_ ~ Poisson(*n*_*i*_*p*_*ij*_). Its conditional mean and variance are both *n*_*i*_*p*_*ij*_, while its marginal mean is *µ*_*ij*_ = *n*_*i*_*π*_*ij*_. The law of total variance gives

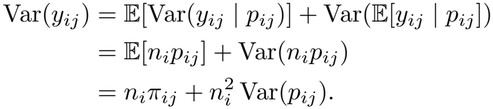

A negative binomial with the same mean *µ*_*ij*_ = *n*_*i*_*π*_*ij*_ has variance 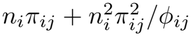. Equating these two count variances and cancelling their common Poisson term gives

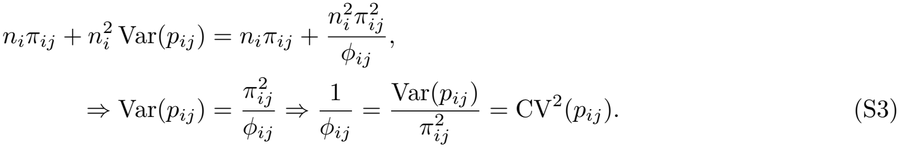

This is the construction of Jun et al. [2026], where the dispersion was written as this CV^2^ directly.

#### The Dirichlet case

Take *F* (***α***_*i*_) to be Dirichlet(***α***_*i*_) in the conditional Poisson model above. Here 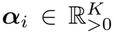, the concentration is *κ*_*i*_ = ∑ _*k*_ *α*_*ik*_, and the mean is ***π***_*i*_ = ***α***_*i*_/*κ*_*i*_, so that *α*_*ij*_ = *κ*_*i*_*π*_*ij*_ is the unnormalised, or absolute, abundance. Dropping the sample index, the marginal of a Dirichlet component is *p*_*j*_ ~ Beta(*α*_*j*_, *κ* − *α*_*j*_), with

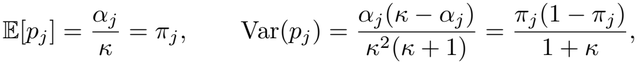

so that

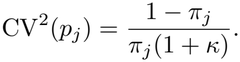

Substituting this expression into the variance-matching relation (S3) gives

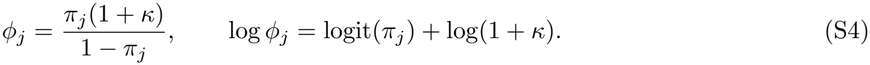

Thus, a Dirichlet model for variation in the latent composition motivates a log precision that is linear in logit abundance, with unit slope and intercept log(1 + *κ*). This provides the basis for the abundance-dependent precision model in (4).

#### Reading the result

Equation (S4) motivates *f* (*π*) = *b*_*π*_ logit(*π*) and the prior centred at *b*_*π*_ = 1 in §3. The intercept *b*_0_ represents the common concentration through log(1 + *κ*), while feature offsets *b*_*j*_ allow departures from this shared precision curve. For rare features, *ϕ*_*j*_ ≈ (1 + *κ*)*π*_*j*_, providing the abundance dependence underlying the regularisation in §2.4. Allowing the concentration to vary by sample gives log *ϕ*_*ij*_ = logit(*π*_*ij*_) + log(1 + *κ*_*i*_). This motivates the term 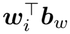 in (4): sample indicators allow each sample a shared log-precision offset informed by all *K* features.

### A.2 Log-ratio coordinates and the softmax

For a composition ***π*** = (*π*_1_, …, *π*_*K*_) with positive entries summing to one, the additive log-ratio coordinates against feature *K* are

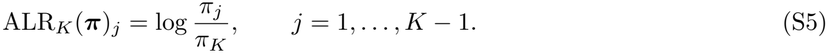

They form an unconstrained vector in ℝ^*K−*1^ but depend on the choice of reference feature. The centred log-ratio coordinates are

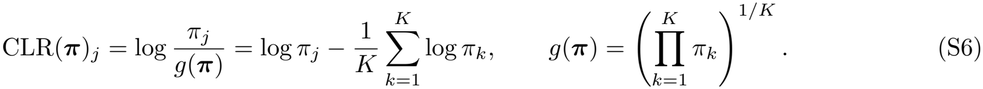

They treat the features symmetrically and lie in the zero-sum subspace. For any zero-sum vector ***z***, the inverse CLR is the softmax,

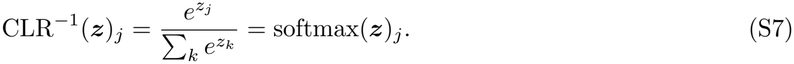

#### Coordinates for the linear predictor

The softmax is invariant to adding one vector to every ***β***_*j*_, so a constraint is needed to identify the coefficients, and the two natural constraints correspond to the two coordinate systems above. Under the ALR constraint ***β***_*K*_ = **0**, *η*_*iK*_ = 0 and the linear predictor is ALR_*K*_(***π***_*i*_), the log-ratios against feature *K*. Under the CLR constraint ∑_*j*_ ***β***_*j*_ = **0**, the predictor sums to zero over features, 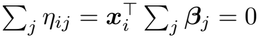, so it lies in the zero-sum subspace and equals CLR(***π***_*i*_) with no centring. The two are representatives of the same fit: any two coefficient sets that give the same composition for every sample differ by one vector ***c*** added to every ***β***_*j*_, so the CLR representative of an ALR fit is 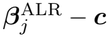 with ***c*** chosen to make the sum over features vanish, and 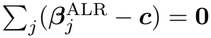 gives 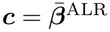, which is (6). The two predictors therefore differ by the common shift 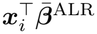, which the softmax cancels, so the constraints parameterise the same mean model.

### A.3 Gradient of the CLR contrast in ALR coordinates

Let *p* index the coefficient for the binary condition contrast and stack the fitted ALR coefficients as 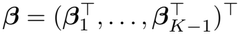, with ***β***_*K*_ = **0**. Equation (7) then becomes

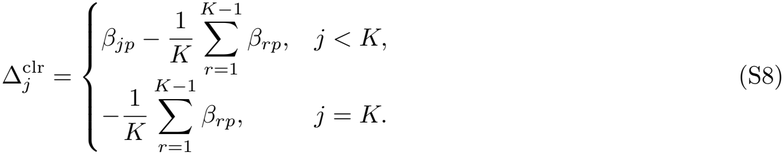

It follows that 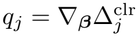 has entries

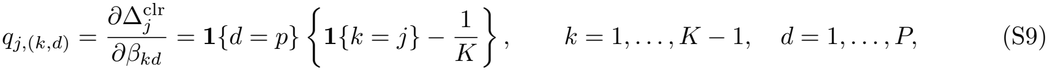

where **1**{*k* = *j*} = 0 for every retained block when *j* = *K*. Thus, for *j < K*, the (*j, p*) entry is 1 − 1/*K*, the other entries in the *p*th coefficient column are −1/*K*, and all entries for *d* ≠ *p* are zero; for the reference feature *j* = *K*, every retained entry in that column is −1/*K*. Since 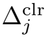 is linear in ***β***, its variance is obtained exactly from the coefficient covariance; under the Gaussian Laplace approximation, this gives

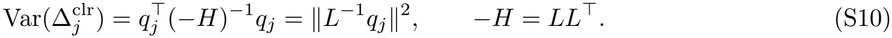

### A.4 Negative binomial information and zero-count penalties

This appendix derives the fixed-precision Fisher information and the zero-count penalties used in §2.4.

#### Fisher information with precision held fixed

For one count *y* ~ NB(*µ, ϕ*) with E[*y*] = *µ* and Var(*y*) = *µ* + *µ*^2^/*ϕ* = *µ*(*µ* + *ϕ*)/*ϕ*, the log density is

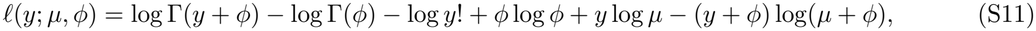

and the score with respect to *µ* is

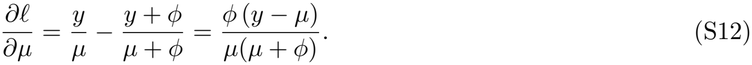

The variance of the score is the Fisher information about *µ*,

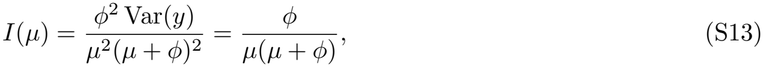

and on the scale of the linear predictor, *η* = log *µ*, the chain rule multiplies it by (*dµ/dη*)^2^ = *µ*^2^:

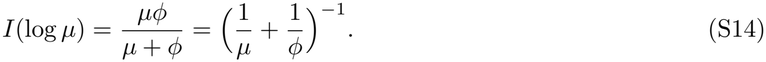

#### The cost of overshooting at an observed zero under fixed dispersion

The zero-count score shows directly how precision controls the likelihood penalty for increasing the fitted mean. With *ϕ* held fixed and *µ* = *e*^*η*^, *l*(0; *µ, ϕ*) = *ϕ* log{*ϕ/*(*ϕ* + *e*^*η*^)} and

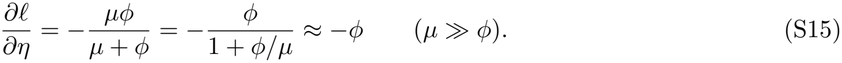

The magnitude of the score is bounded by *ϕ*, so a small fixed precision makes an observed zero penalise increases in the log mean only weakly. Equivalently, increasing the log mean by Δ ≥ 0, from *µ*_0_ to *µ*_0_*e*^Δ^ on the count scale, incurs the log-likelihood loss

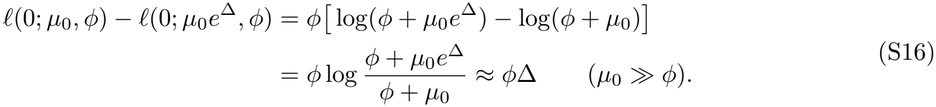

This is the same score argument integrated over the increase in log mean: the score remains approximately −*ϕ* throughout the interval. For *m* independent observations that are all zero and share the same mean and precision, the losses add, giving approximately *mϕ*Δ. The exact loss is 1.97 nats at *ϕ* = 0.05, *µ*_0_ = 1, *m* = 10, Δ = 4.

#### The cost of overshooting under abundance-dependent dispersion

With *b*_*π*_ = 1, exponentiating (4) gives

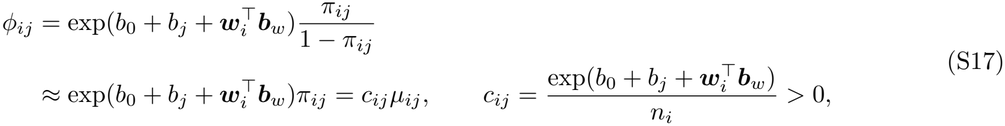

where the approximation uses *π*_*ij*_ ≪ 1 and *µ*_*ij*_ = *n*_*i*_*π*_*ij*_. Holding the library size and the other dispersion predictors fixed makes *c*_*ij*_ constant as the fitted proportion varies. We suppress the indices and work with the approximation *ϕ* = *cµ*, assuming the proportion remains small throughout the increase in mean. Substitution into the zero-count log likelihood gives

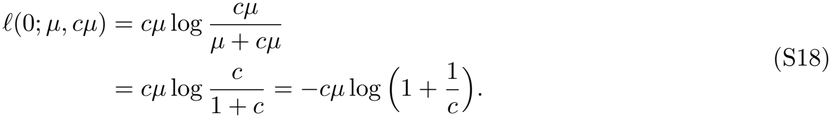

Writing *µ* = *e*^*η*^, the score along this path, with both mean and precision changing, is

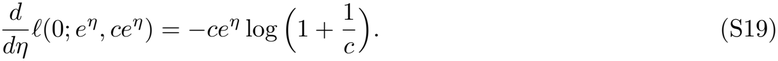

The magnitude of the coupled score in (S19) grows exponentially with *η*, whereas the fixed-precision score in (S15) is bounded in magnitude by *ϕ*. As above, subtracting the log likelihood at the increased mean from that at the starting mean gives

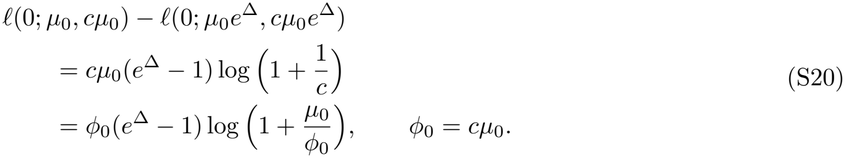

For *m* independent zeros sharing these parameters, the total loss is *m* times this expression, or 81.6 nats for the example above. Thus, coupling precision to abundance makes the zero-count penalty grow as *e*^Δ^ − 1, rather than approximately linearly in Δ, giving observed zeros increasing resistance to upward shifts in the fitted mean.

### A.5 Sampler and initialisation

Stan’s default initialisation draws every unconstrained parameter from Uniform(−2, 2). In the non-centred parameterisation *b*_*j*_ = *σ*_*b*_*z*_*j*_, these initial values can produce extreme dispersion offsets and very small precisions, leading to poor initial exploration. We therefore initialise chains near the prior centre with Normal(0, 0.1) jitter seeded by the replicate number, and initialise *b*_0_ using a method-of-moments estimate. We observed no recurrence of the initialisation failures with this strategy.

## B Simulator details

We describe a shared simulator that contains several simulation models used for compositional sequencing data as special or limiting cases, then give its calibration and experimental settings for miRNA and microbiome data. The Dirichlet layer is part of this data-generating construction; NBSR itself uses a negative binomial likelihood and does not assume a Dirichlet-distributed composition.

### B.1 Simulator model and ground truth

For sample *i* in condition *g*_*i*_ ∈ {0, 1}, let 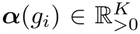 denote the mean unnormalised latent abundances, with total *κ*(*g*) = ∑_*j*_ *α*_*j*_(*g*), and let Σ be their log-scale covariance matrix. The Dirichlet–multinomial logistic-normal (DM-LN) simulator generates

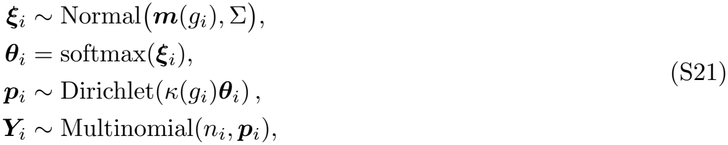

where *n*_*i*_ is the library size and

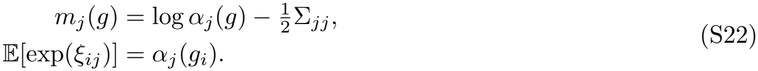

The logistic-normal layer introduces covariance in the composition, the Dirichlet layer adds variation around ***θ***_*i*_, and multinomial sampling generates the observed counts.

The correction −Σ_*jj*_/2 in (S22) preserves the mean unnormalised abundance before the random weights are normalised. Without it, the mean weight would be *α*_*j*_(*g*_*i*_) exp(Σ_*jj*_/2); a feature with log-scale variance 3 would have its mean weight inflated by a factor of about 4.5. The correction does not force E[***θ***_*i*_] to equal ***α***(*g*_*i*_)/*κ*(*g*_*i*_), because normalisation is nonlinear.

#### Connections to existing simulation models

Setting Σ = **0** makes ***θ***_*i*_ = ***α***(*g*_*i*_)/*κ*(*g*_*i*_) and recovers the Dirichlet–multinomial generator of Jun et al. [2026] exactly; the miRNA benchmark uses this special case (Appendix B.2), while the microbiome benchmark retains both latent layers with Σ estimated from stool controls (Appendix B.3). It also reproduces the common-scale gamma-abundance simulation in Zhou et al. [2022]: normalising independent gamma variables with a common scale gives a Dirichlet composition, followed by multinomial sampling.

As *κ*(*g*) → ∞ with ***α***(*g*)/*κ*(*g*) and Σ fixed, the Dirichlet variation vanishes and the generator becomes multinomial logistic-normal,

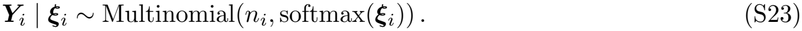

This is the count model used by pibble/fido [Silverman et al., 2022] and, with the parameter mapping below, the log-normal-abundance simulation used to evaluate LinDA [Zhou et al., 2022].

#### Parameter mapping for LinDA

For a binary exposure without confounders, LinDA generates independent log-normal absolute abundances with log means 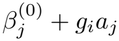 and log variances 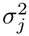. Here *a*_*j*_ denotes LinDA’s effect coefficient, written as *α*_*j*_ in that paper, to distinguish it from our mean abundance *α*_*j*_(*g*). Choose

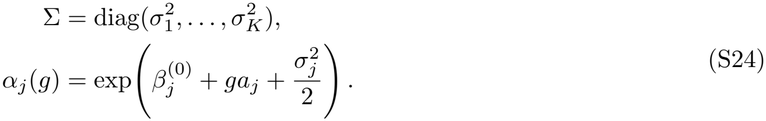

The mean correction then gives exactly LinDA’s normal mean and absolute effect:

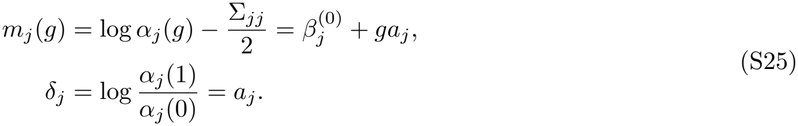

Setting ***p***_*i*_ = ***θ***_*i*_ removes the additional Dirichlet variation and reproduces LinDA’s construction: draw ***ξ***_*i*_, apply the softmax, and sample multinomial counts.

Because our parameterisation ties *κ*(*g*) to ∑_*j*_ *α*_*j*_(*g*), this construction is a limiting case of (S21). Specifically, multiply the abundance vectors in both conditions by a common *t >* 0:

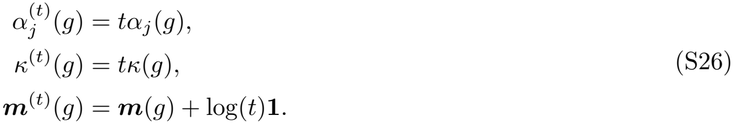

The common shift leaves the softmax composition unchanged, and the common scaling leaves every *δ*_*j*_ unchanged. As *t* → ∞, the Dirichlet variation vanishes, yielding LinDA’s count distribution while changing only the unobserved common scale of absolute abundances. For continuous exposure or confounders, replace *ga*_*j*_ by 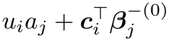, where *u*_*i*_ is the exposure and ***c***_*i*_ contains the confounders in the notation of Zhou et al. [2022].

#### Connection to Poisson-lognormal simulation

The Poisson-lognormal simulation used to evaluate ANCOM-BC2 [Lin and Peddada, 2024] draws the count of feature *j* in sample *i* as 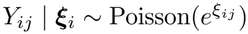, independently across *j*, with ***ξ***_*i*_ normal as in (S21). Given ***ξ***_*i*_, the total ∑_*j*_ *Y*_*ij*_ is Poisson with mean 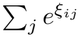, and conditioning on the total equal to *n*_*i*_ gives the multinomial of (S23). The two schemes thus share the count model given ***ξ***_*i*_ and *n*_*i*_ but are not equivalent as generators: in (S21) the library size is fixed and carries no information about ***ξ***_*i*_, whereas in the Poisson-lognormal model the total is Poisson with mean 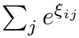, so a large total is evidence that the sample’s total latent abundance is large, and the distribution of ***ξ***_*i*_ given the total is no longer the normal it was drawn from.

#### Perturbations and targets

For each replicate, we perturb selected features through 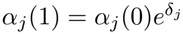 and set *δ*_*j*_ = 0 for the remaining features. The target composition is *π*_*j*_(*g*) = *α*_*j*_(*g*)/*κ*(*g*), giving the known effects and shifts

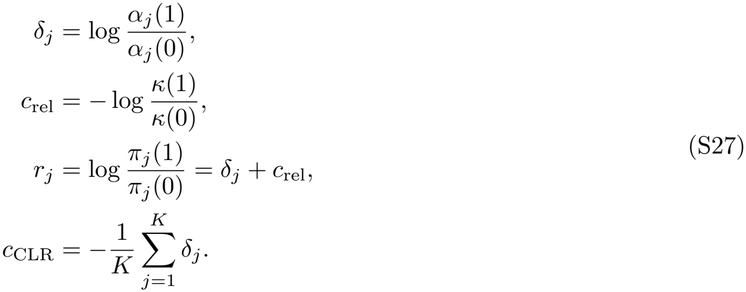

Evaluation uses the relevant target for each method, with CLR centring computed over the feature panel retained after filtering. The domain-specific perturbation schemes, library sizes, and filtering rules are given below.

### B.2 miRNA calibration and benchmark

#### Calibration and data characteristics

We use the calibration of Jun et al. [2026] based on the microRNAome data [McCall et al., 2017], extending the benchmark to larger sample sizes. The calibration pipeline retains human miRNAs listed in mirGeneDB, excludes libraries with fewer than 100,000 miRNA reads, and obtains a maximum-likelihood Dirichlet concentration vector separately for each cell type. The benchmark uses the CD4^+^ T-lymphocyte estimate for 596 miRNAs; 200 with *α*_*j*_ *<* 1 are set to 10^*−*3^. A small number of abundant miRNAs account for much of the composition, while many features have low abundance. We set Σ = **0** in (S21), so each sample is generated directly from the calibrated Dirichlet–multinomial distribution.

#### Perturbations, depth, and filtering

The LOW, MED, and HIGH settings select perturbed features by baseline abundance and multiply their concentrations by 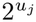, with *u*_*j*_ drawn uniformly from the specified interval. LOW perturbs 20 features with *α*_*j*_ ∈ (1, 10] and *u*_*j*_ ∈ [0.5, 5]; MED perturbs 10 with *α*_*j*_ ∈ [10, 50) and *u*_*j*_ ∈ [0.25, 2.5]; HIGH perturbs 5 with *α*_*j*_ *>* 50 and *u*_*j*_ ∈ [0.125, 1.25]. The natural-log effect in (S27) is *δ*_*j*_ = *u*_*j*_ log 2. The library size *n*_*i*_ of each sample is the product of a total read count drawn from Uniform(10^6^, 10^8^) and a miRNA capture fraction drawn from Uniform(0, 0.5), rounded up, which gives a median of about 10^7^ reads with an interquartile range of 3.5 × 10^6^ to 1.9 × 10^7^; features observed in fewer than two samples are dropped, leaving approximately 400 per replicate. We use *n* ∈ {10, 20, 40} samples per condition and 20 replicates per setting, giving 180 datasets. The relative-scale shifts *c*_rel_ are approximately −0.12, −0.16, and −0.22 in LOW, MED, and HIGH, respectively.

#### Computation

Each HMC fit uses four chains, each with 1,000 warm-up and 4,000 sampling iterations. We set `adapt_delta` = 0.95 and maximum tree depth 12. Chains are initialised at the prior centre with the dispersion intercept set from a method-of-moments estimate (Appendix A.5). No fit had a divergent transition or a post-warm-up tree-depth saturation; across all 73,000 estimand posteriors, 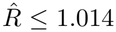 and bulk effective sample size was at least 536 (median 26,000, exceeding the 16,000 draws because NUTS chains are antithetic on smooth posteriors). Median wall time per fit was 50, 132, and 345 minutes at *n* = 10, 20, 40 on four cores.

### B.3 Microbiome calibration and benchmark

#### Calibration data and characteristics

We calibrate the microbiome benchmark to the stool 16S data of Baxter et al. [2016], distributed by MicrobiomeHD [Duvallet et al., 2017] and aggregated to genus. The calibration set contains 172 healthy controls and 249 genera observed in them, with median library size 9,000. Compared with the miRNA data, reads are spread more diffusely over features, and many genera are absent from most samples. Genera are stratified by mean proportion: HIGH above 1%, MED between 0.1% and 1%, and LOW below 0.1%. A Dirichlet–multinomial fit to the controls gives concentration *κ* = 38 and reproduces their zero fractions, but does not reproduce their covariance and heterogeneous variability. The prevalent genera have a broad range of correlations and variances relative to the single-concentration Dirichlet prediction, motivating the DM-LN with additional logistic-normal layer in (S21).

#### Concentration and covariance calibration

The fitted control vector is rescaled to *κ*(0) = 100, retaining its baseline proportions. At the fitted concentration 38, the Dirichlet layer’s log-scale variance, approximately *ψ*′(*κπ*_*j*_) with *ψ*′ the trigamma function, already exceeds the Poisson log-normal latent variance for almost every genus, leaving little room for an additional layer; at *κ* ≥ 300, the sparse genera lose their zeros. The choice *κ*(0) = 100 retains sparsity while allowing additional variation from the logistic-normal layer. Increasing concentration reduces variation in the Dirichlet layer; it does not by itself describe the total variability once the logistic-normal layer is added.

We estimate a low-rank-plus-diagonal covariance,

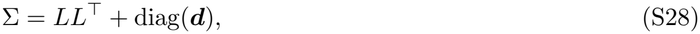

from the 172 controls. A Poisson log-normal fit [Chiquet et al., 2021] with log library size as the offset supplies the latent covariance among the genera. Its restriction to the 53 prevalent genera, those present in at least half the controls, gives the factor matrix *L* through its top five eigenpairs, which carry 53% of the trace; the 196 rare genera have zero loadings. The diagonal is estimated separately for the two groups of genera.

For a prevalent genus, let 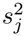 be the target for Σ_*jj*_: the log-scale variance at which the logistic-normal layer, on top of the Dirichlet layer at *κ*(0) = 100, reproduces the genus’s observed variance of proportion in the controls. The diagonal tops the factor part up to this target, 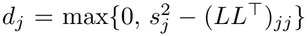, so that 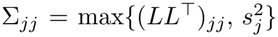. For 40 of the 53 prevalent genera the factor part alone exceeds the target, so *d*_*j*_ = 0 and the genus is more variable in the generator than in the controls. For a rare genus, the variance of proportion is not estimable from mostly zero counts, so the target is instead *v*_*j*_, its latent log-scale variance in the Poisson log-normal fit. Of this total, the Dirichlet layer accounts for about *ψ*′(*κ*(0)*π*_*j*_), its own log-scale variance for a genus at proportion *π*_*j*_, and the diagonal takes the remainder, *d*_*j*_ = max{0, *v*_*j*_ − *ψ*′(*κ*(0)*π*_*j*_)}. This remainder is positive for only two of the 196. We further capped the diagonal at *d*_*j*_ ≤ 3 − (*LL*^*⊤*^)_*jj*_, so a genus whose variance comes partly from the diagonal has total log-scale variance at most 3; the factor part alone, estimated from the prevalent genera, is not capped. The cap is a safeguard rather than an estimate: at log-scale variance 3 (standard deviation about 1.73), a draw two standard deviations above the mean already multiplies a genus’s unnormalised abundance by 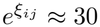, and a rare genus allowed more would occasionally take over a sample. The resulting Σ_*jj*_ ranges from 0.09 to 10 among the prevalent genera, with median 1.6, and is zero for 194 of the 196 rare genera, whose proportions vary only through the Dirichlet layer and the shared normalising denominator.

#### Perturbations, depth, and filtering

Three cases perturb genera with log-uniform fold-change magnitudes of 1.25–2 in HIGH, 1.5–4 in MED, and 2–8 in LOW. ALL25 perturbs 5, 10, and 10 genera from these strata; ALL50 perturbs 10, 20, and 20, so that half of HIGH changes; BAL50 perturbs 10, 20, and 20 with exactly half of each stratum up and half down. ALL25 and ALL50 use upward perturbations, whereas BAL50 reduces the directional imbalance. The concentration is constant within each condition and changes with the perturbations through *κ*(*g*) = ∑_*j*_ *α*_*j*_(*g*). The library size *n*_*i*_ of each sample is resampled with replacement from the observed totals of the 172 healthy controls, which range from 764 to 100,046 reads with median 9,000 and mean 15,700. Only genera with no reads in any sample of a replicate are dropped; no additional prevalence filter is applied to the generated panel, and method-specific filtering is described in Appendix D. Rare LOW genera perturbed upward can be absent from every control sample and present in treated samples, so the benchmark includes observed group-specific absence without imposing a separate structural-zero mechanism. We use *n* ∈ {40, 80, 160, 320} samples per condition and 20 replicates per case.

#### Generator validation

Table S1 compares simulated controls with the observed controls. The log-normal layer brings the correlation spread, strong positive pairs, and leading principal components closer to those of the observed controls, while broadening the distribution of genus-specific variance ratios relative to the Dirichlet–multinomial. It produces more zeros in HIGH and fewer in LOW than observed in the controls. The remaining mismatch is greatest at the extremes: the observed data contain genera with both lower and higher variability than the generator reproduces. The mean correction in (S22) is important: the uncorrected layer shifts the simulated composition toward sparse, variable genera and reduces the share of HIGH genera.

## C Detailed results

This appendix reports the full calibration, decision-rule, sensitivity, and method-comparison results summarised in the main text.

### C.1 Variance omitted by a fixed shift and by the Laplace approximation

Table S2 compares the sampler and the Laplace approximation on the same replicates. Rankings and point estimates agree at every *n*; the intervals differ at small *n*, where the Laplace posterior of a perturbed feature is narrower than the sampler’s, so its coverage is lower and its false discoveries at lfsr ≤ 10^*−*3^ more numerous, and the difference closes by *n* = 40. Null features are unaffected at every *n*. With the empirical-Bayes prior of §3 the Laplace fit loses some coverage and ranking at *n* = 40: on a panel that is mostly null the elicited scale tracks the scatter of the null estimates, which is estimation noise, so the prior tightens as the data improve and shrinks the effects that the data speak to. The benchmarks therefore use the fixed scale, and the empirical-Bayes scale is reserved for real data, where no scale is given; with ample data a diffuse prior is a defensible choice as well, since the likelihood then dominates it.

#### Variance decomposition of the adjusted effect

Table S3 decomposes the variance of the adjusted effect 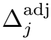 into the three terms of (13). The HMC columns give the shift’s variance, twice its covariance with the CLR effect, and the fixed-shift variance 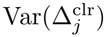, each as a fraction of the sampler’s full variance 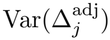 for the same feature. The Laplace columns give the Laplace fit’s full variance and its fixed-shift variance on the same scale, so that the first of the two corresponds to the Laplace fit with Gaussian draws and the shift recomputed per draw, and the second to the Laplace fit with the delta method. The ratios are formed feature by feature, because the variances themselves differ by orders of magnitude across strata, and then averaged.

For null features and for the LOW perturbed features the shift’s variance and its covariance with the effect are a few percent of the total and nearly cancel, so a fixed shift costs nothing there. The shift’s share grows with the precision of the feature: it is a quarter to a third (0.26–0.34) of the variance in MED and most (0.76–0.91) of it in HIGH, whose five perturbed features are the most abundant in the panel and have the tightest posteriors. The covariance term is positive on average but smaller than 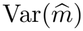, and it enters (13) with the opposite sign, so the fixed-shift variance 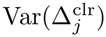 understates 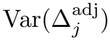 in HIGH and MED.

The Laplace approximation’s full variance is below the HMC sampler’s for the perturbed features at small *n*, closes as *n* grows (0.90 to 0.97 for HIGH, 0.83 to 0.96 for MED, 0.79 to 0.93 for LOW), and matches the sampler’s for null features (1.03). Holding the shift fixed inside the Laplace fit compounds the two gaps, as the last column shows: at *n* = 10 about a quarter of the variance is missing (0.74, 0.76 and 0.78 for HIGH, MED and LOW); the one exception is HIGH at *n* = 40, where the ratio overshoots slightly. Recomputing the shift per draw costs nothing and removes the fixed-shift gap while the Laplace gap closes as *n* grows.

### C.2 Thresholds on the local false sign rate

Posterior sign probabilities provide an effective ranking, but under a continuous prior a threshold on them is not a frequentist error rate for an exact null. Table S4 shows this on the miRNA benchmark with three thresholds on the local false sign rate, the first of which is the usual rule that the 95% interval excludes zero: it declares a null feature in about half of its calls, a threshold of 0.01 still leaves an FDR of 0.16–0.35, and only lfsr ≤ 10^*−*3^ brings the FDR to the nominal level while keeping almost all of the power. Both benchmarks report this fixed rule and the Wald statistic formed from the posterior mean and standard deviation of the per-draw adjusted effect, followed by Benjamini–Hochberg; the microbiome and real-data headline numbers use the Wald rule and the miRNA headline the fixed lfsr rule.

### C.3 Microbiome benchmark: full results and the base model

Table S5 gives the full microbiome benchmark with NBSR’s base dispersion model, without the per-sample offsets that the main text’s Table 2 uses. For the microbiome benchmark, NBSR uses prior scales of 10 on the intercept row and 1 on the treatment row. This choice is motivated partly because a tight intercept prior shrinks the weakly identified intercepts of rare genera and biases their fold changes while a wide one costs nothing elsewhere. It estimates the shift as the mode over all genera and is called by the posterior-*z* Wald *p* with Benjamini–Hochberg, by lfsr ≤ 10^*−*3^, and by the delta-method statistic of (21) with the shift held fixed and Benjamini–Hochberg. LinDA and ALDEx2 use their adjusted *p* at default settings, and ANCOM-BC2, with its 10% prevalence cut throughout, is shown at its default rule, Holm adjustment with the sensitivity filter, and with Holm alone; all calls are at 0.05. At the methods’ stated rules, NBSR’s posterior-*z* and lfsr rules hold the FDR except in the unbalanced settings at *n* = 320, and the delta-method rule runs higher. LinDA’s FDR rises with *n* in the unbalanced settings, ALDEx2 is less powerful, and ANCOM-BC2 is conservative under its sensitivity filter and far from control without it.

Table S6 gives each method’s power where its realised FDR, pooled over replicates, is exactly 0.05, so that the methods are compared at a common error rate rather than at their own, genera a method did not test never being called; it reports NBSR with and without the per-sample offsets. At a common realised FDR of 0.05, NBSR’s best rule has the highest power at every sample size in every setting with either dispersion model, and the per-sample offsets raise its power in the unbalanced settings at *n* ≥ 80, most at *n* = 320 in ALL50, where the base model’s excess FDR costs it power when matched down to 0.05.

Figures S1 and S2 plot each method’s estimated log fold change against the true absolute-abundance effect for every genus in ALL50 and BAL50, on the natural-log scale. For NBSR the estimate is the posterior mean of the shift-adjusted effect; for the other methods it is their reported effect. Perturbed genera are coloured by direction and unperturbed genera, whose true effect is zero, lie in grey along the vertical line at *x* = 0. ALDEx2 estimates the CLR effect, which in ALL50 lies below the absolute effect by the CLR shift for every genus, so against the absolute truth its estimates are displaced the RMSE reported in the figure panel exceeds its entries in Table 2, which score it against its CLR target (Appendix D); in BAL50 the shift is near zero and the two targets coincide. The genera removed by ANCOM-BC2’s prevalence cut are absent from its panels and the number of perturbed genera among them is given in the panel labels.

In ALL50, where fifty genera increase, the compositional shift lowers the CLR effect of every unchanged genus by the CLR shift (about −0.21 on average). ALDEx2 tests the CLR contrast of each genus against zero with no correction for the shift, so its null-genus estimates sit at the CLR shift at every sample size, and LinDA’s mode-based correction leaves a smaller residual that shrinks more slowly than its standard error; in BAL50, where the CLR shift is near zero, both are close to zero. A bias that stays while the standard error shrinks turns into false discoveries as *n* grows, which is why a method under control at small *n* can lose control with more data. NBSR’s null-genus estimates average close to zero at every *n*; the base model’s excess at *n* = 320 is removed by the per-sample offsets of the next paragraph (Table S7).

#### Per-sample dispersion offsets

Let *n* be the number of samples, ***e***_*i*_ ∈ ℝ^*n*^ the *i*th standard basis vector and **1**_*n*_ the vector of ones. The centred one-hot indicator of sample *i* is ***w***_*i*_ = ***e***_*i*_ − **1**_*n*_/*n*, and with ***b***_*w*_ ∈ ℝ^*n*^ the term 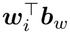 of (4) equals 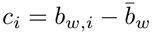, where 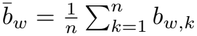. The dispersion model is then

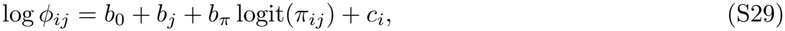

one offset per sample added to the log-precision of every feature in that sample. This adds *n* parameters, but they are cheaply identified. The *c*_*i*_ sum to zero, so they are identified separately from *b*_0_, and each *c*_*i*_ is one scalar shared by all *K* features of sample *i* that does not enter the mean, so the *K* residuals *y*_*ij*_ − *µ*_*ij*_ of the sample jointly measure how much more or less variable it is than *b*_0_ + *b*_*j*_ + *b*_*π*_ logit(*π*_*ij*_) predicts: one parameter is estimated from *K* counts. The offsets cannot absorb the compositional shift; what they change is how much each sample is trusted. In the negative binomial likelihood a count enters the estimate of ***β***_*j*_ with weight inversely proportional to its variance 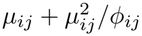 of (S1), so *c*_*i*_ scales the weight of every count of sample *i*. Without the offsets, samples with the same covariates share the precision *b*_0_ + *b*_*j*_ + *b*_*π*_ logit(*π*_*ij*_) for every feature, so among them a noisy sample is over-trusted and a precise one under-trusted.

Table S7 compares the base dispersion model with the offsets on the three cases of the benchmark, both fitted by Laplace approximation with the microbiome prior and the prior *c*_*i*_ ~ *N* (0, 2) on the offsets at the posterior-*z* Wald rule with Benjamini–Hochberg. The offsets add a little power in every case, but remove the excess FDR of the unbalanced cases at *n* = 320 at no cost in BAL50, and shrink the small positive bias of the null estimates.

The gain has two sources. One is the between-condition difference in concentration: in ALL25 and ALL50, the treated group has the higher concentration, since *κ* = ∑_*j*_ *α*_*j*_ rises when genera gain abundance, and a single intercept *b*_0_ cannot represent two concentrations. The centred indicator columns span the centred treatment indicator, so the offsets absorb the group term log{*κ*(1)/*κ*(0)} (Appendix A.1), and the fitted offsets do differ between the groups in the unbalanced cases. The other is within-group heterogeneity: the true offsets are constant within a group on this benchmark, yet the fitted ones vary within a group, uncorrelated with depth and tracking the sample’s share of zero counts, so the term also lowers the precision of a sample the mean model fits poorly and acts in part as a down-weighting of outlying samples. Whether that down-weighting is a benefit on real data is a separate question; on this benchmark the offsets remove the excess FDR at no cost elsewhere, so Table 2 of the main text reports NBSR with them and Table S5 the base model as the control.

### C.4 A null built from real data

We permuted labels in the colorectal-cancer study of Baxter et al. [2016], 172 healthy and 120 cancer samples, and the *Clostridioides difficile* study of Schubert et al. [2014], 154 healthy and 93 infected, preserving their observed sparsity and between-subject variation while making every genus null with respect to the assigned label. In each replicate we draw 2*n* samples from the pooled two arms of a study and assign *n* to each condition at random, for *n* ∈ {20, 40, 80} and 50 replicates per study and *n*, the same replicates for every method. Every call is a false positive in this analysis.

Each method is run at its own rule: NBSR, fitted with the empirical-Bayes prior, by the posterior-*z* Wald *p* with Benjamini–Hochberg at 0.05, ANCOM-BC2 by Holm with its sensitivity filter, and the others by their adjusted *p* ≤ 0.05. Table S8 gives the mean number of false positives per replicate, the percentage of permutations in which a method called anything, and the fraction of raw *p*-values below 0.05, which is 0.05 for a calibrated test and is taken before any multiplicity adjustment or sensitivity filter. NBSR, LinDA, and ALDEx2 made almost no calls, whereas edgeR—especially its quasi-likelihood test—made many. The raw *p*-values agree: NBSR, ALDEx2, LinDA and DESeq2 have fewer than 5% below 0.05, NBSR and ALDEx2 well under, whereas both edgeR tests and ANCOM-BC2 have 16–32%. ANCOM-BC2 called almost nothing after its sensitivity filter despite strongly non-uniform raw *p*-values, and DESeq2 required its zero-tolerant size-factor estimator to run reliably on the sparser study, its default failing on 132 of the 150 Schubert replicates.

## D Settings for published methods

In this section, we provide details on evaluation of the published methods ALDEx2, LinDA, ANCOM-BC2, DESeq2, edgeR [Fernandes et al., 2014, Zhou et al., 2022, Lin and Peddada, 2024, Love et al., 2014, Robinson et al., 2010]. Every method was fitted to exactly the same inputs with two covariates containing the intercept and the experimental condition. Four of the five methods target the absolute-abundance log-fold change *δ*_*j*_ = log(*a*_*j*_(1)/*a*_*j*_(0)). ALDEx2 [Fernandes et al., 2014] reports a CLR contrast and therefore estimates the relative effect 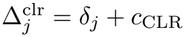 of (9) rather than the absolute effect *δ*_*j*_. We score its estimates against 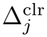, because scoring them against *δ*_*j*_ would charge it for the compositional shift, which it never claims to remove.

### Calls and settings

We use each package’s default settings as far as possible and state here where the analysis departs from them. Two consequences of that choice should be kept in mind when reading the tables. First, the methods do not share a multiple-testing adjustment: LinDA, ALDEx2, DESeq2 and edgeR adjust by Benjamini–Hochberg by default, whereas ANCOM-BC2 adjusts by Holm, which controls the family-wise error rate and is the more conservative, so the comparison of realised FDR across methods is not on an equal footing in that respect. We provided a second fit of ANCOM-BC2 with Benjamini–Hochberg is reported as “ANCOM-BC2, BH” in Table S5. Second, no prevalence filter is applied to any method whose default is none, because a filter removes features from the evaluation and, when a removed feature is perturbed, turns a potential true positive into a false negative; the exception is ANCOM-BC2, whose default prevalence cut of 10% and pseudo-count sensitivity filter are both part of the package’s recommended analysis and are kept.

- **ALDEx2**: `aldex.clr(reads, conds, mc.samples = 128, denom = “all”)`, then `aldex.ttest` and `aldex.effect` with default options. ALDEx2 does not filter any features and tests the whole panel.
- **ANCOM-BC2**: `ancombc2(…, fix_formula = “trt”)` at its defaults: prevalence cut `prv_cut = 0.10`, `pseudo_sens = TRUE`, `p_adj_method = “holm”`, `alpha = 0.05`, no structural-zero detection. The adjustment enters the sensitivity filter as well as the flag: the filter compares the adjusted *p*-values across pseudo-counts, so the Benjamini–Hochberg variant is a separate fit (`p_adj_method = “BH”`) rather than a re-adjustment of the same output. The sensitivity filter withdraws any call whose significance changes with the pseudo-count.
- **DESeq2**: `DESeqDataSetFromMatrix(…, design = ~trt)` then `DESeq()` with the Wald test and median-of-ratios size factors. The paper reports the unshrunken coefficient and its standard error from `results()`, which has `independentFiltering=TRUE` as default; the shrunken one from `lfcShrink(type = “apeglm”)` is in the released tables. Shrinkage does not change the test, so the two share the same *p*-values, as the package intends.
- **edgeR**: `calcNormFactors` for TMM [Robinson and Oshlack, 2010], `estimateDisp` on the design `~trt`, then two variants, the current quasi-likelihood F test (`glmQLFit` and `glmQLFTest`) and the older likelihood-ratio test (`glmFit` and `glmLRT`). No `filterByExpr` step is applied, so edgeR tests the whole panel. The two differ in the fitted coefficient as well as the test.
- **LinDA**: `linda(formula = “~trt”, feature.dat.type = “count”)` from `MicrobiomeStat`, at its defaults: `prev.filter`, `mean.abund.filter` and `max.abund.filter` at 0, and `p.adj.method = “BH”`. The three filters are the package defaults (zero), so LinDA tests the whole panel; its winsorisation, its pseudo-count of 0.5 and its Benjamini–Hochberg adjustment are likewise the defaults.

Estimates that a package reports in log_2_ are converted to natural logarithms, with their standard errors, before any comparison.

### Filtering details

Two methods decline to test part of the panel and this is reported rather than absorbed. ANCOM-BC2 drops features below its prevalence cut: on the miRNA benchmark 446, 434 and 1,413 features at *n* = 10, 20 and 40, pooled over the sixty replicates, none of them perturbed, and at *n* = 40 exactly the lowest abundance band, so the exclusion can only lower a false discovery rate. On the microbiome benchmark the same cut does remove perturbed genera, 3.8–4.7 of the 25 per replicate in ALL25, 7.8–8.8 of the 50 in ALL50 and 9.3–11.2 in BAL50. DESeq2’s independent filtering is different in kind: it returns an effect estimate but no adjusted *p*-value for filtered features; none of the perturbed features is dropped so the filtering can only lower its false discovery rate. RMSE is computed over the perturbed features only, so this filtering does not enter it. NBSR, LinDA, ALDEx2, and edgeR test every feature.

**Table S1:** Generator validation against 172 observed healthy controls. Simulated controls are pooled over consecutive ALL25 replicates at *n* = 80 to match the observed sample count. Correlation summaries use prevalent genera after CLR transformation with pseudocount 0.5: standard deviation of pairwise correlations, number of pairs above 0.5, and the share of the correlation matrix’s trace in its first and first five principal components. Variance ratios compare each prevalent genus’s variance of proportion with the single-concentration Dirichlet prediction; zero fractions are reported by abundance stratum.

|  | prevalent | corr. sd | pairs > 0.5 | PC1 | PC1–5 | var. ratio q10 / med / q90 | zeros HIGH / MED / LOW |
|---|---|---|---|---|---|---|---|
| observed controls (Baxter) | 53 | 0.183 | 18 | 0.158 | 0.406 | 0.02 / 0.71 / 3.95 | 0.026 / 0.488 / 0.950 |
| DM-LN, (S21) | 56 | 0.175 | 14 | 0.159 | 0.370 | 0.32 / 0.57 / 2.83 | 0.091 / 0.466 / 0.887 |
| Dirichlet–multinomial, Σ = 0 | 51 | 0.087 | 0 | 0.055 | 0.223 | 0.65 / 0.98 / 1.46 | 0.030 / 0.522 / 0.950 |

**Table S2:** Sampler against Laplace approximation pooled over all replicates and simulation settings. “Laplace, EB” replaces *σ*_*β*_ = 1 by NBSR’s empirical-Bayes elicitation (§3 of the main text). Coverage and *z*-sd of the 95% interval of Δ^adj^; TP, FP and FDR at lfsr ≤ 10^*−*3^; replicates (of 60) in which every perturbed feature outranks every null one.

|  |  | perturbed |  | null |  | lfsr ≤ 10<sup>−3</sup> |  |  |  |
| *n* | method | cov. | *z*-sd | cov. | *z*-sd | TP | FP | FDR | perfect |
|---|---|---|---|---|---|---|---|---|---|
| 10 | HMC | 0.971 | 0.89 | 0.979 | 0.83 | 635 | 5 | 0.008 | 31 |
|  | Laplace | 0.931 | 1.04 | 0.975 | 0.86 | 643 | 31 | 0.046 | 31 |
|  | Laplace, EB | 0.921 | 1.06 | 0.975 | 0.84 | 637 | 35 | 0.052 | 26 |
| 20 | HMC | 0.963 | 0.93 | 0.969 | 0.90 | 672 | 8 | 0.012 | 41 |
|  | Laplace | 0.953 | 0.99 | 0.970 | 0.90 | 677 | 20 | 0.029 | 39 |
|  | Laplace, EB | 0.923 | 0.99 | 0.974 | 0.86 | 670 | 21 | 0.030 | 35 |
| 40 | HMC | 0.933 | 1.03 | 0.959 | 0.97 | 687 | 36 | 0.050 | 46 |
|  | Laplace | 0.940 | 1.06 | 0.965 | 0.93 | 687 | 25 | 0.035 | 47 |
|  | Laplace, EB | 0.879 | 1.04 | 0.968 | 0.88 | 682 | 44 | 0.061 | 36 |

**Table S3:**
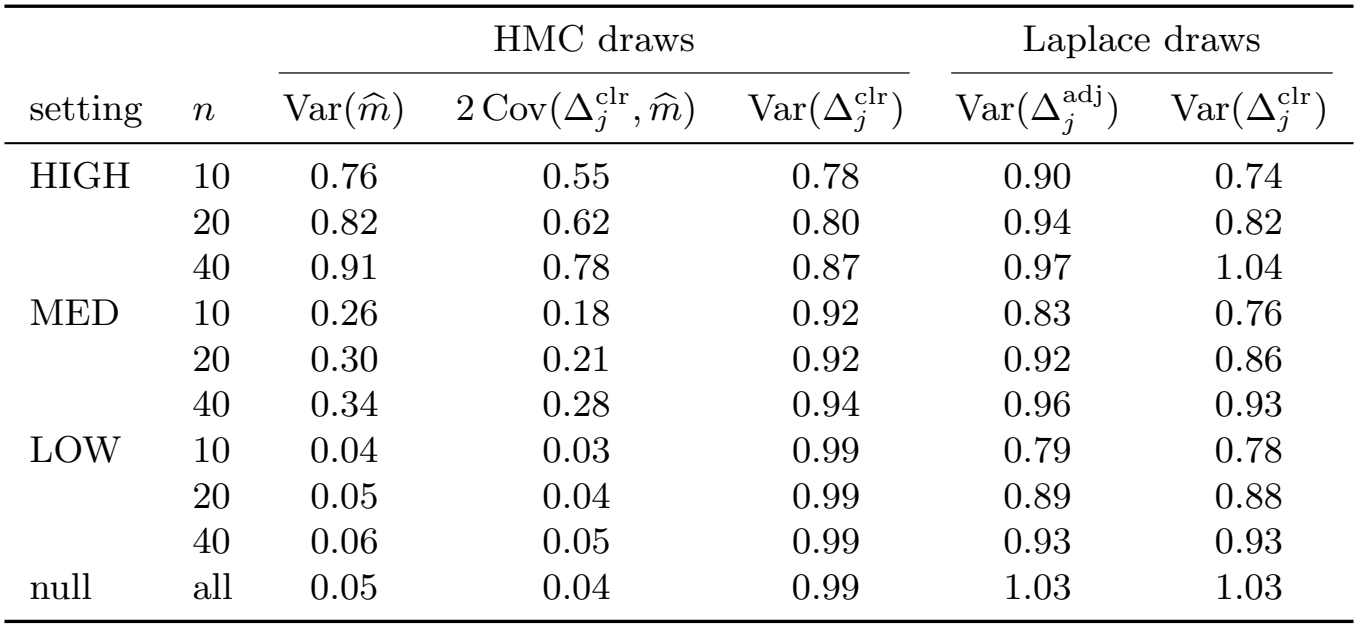
Variance decomposition of the adjusted effect 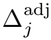 on the miRNA benchmark. Each entry is the named quantity divided by 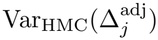 for the same feature and replicate, averaged over the perturbed features of the setting in 20 replicates; the null row pools all null features.

|  |  | HMC draws |  |  | Laplace draws |  |
| setting | *n* | Var(*m̂*) | 2 Cov(Δ<sub>*j*</sub><sup>clr</sup>, *m̂*) | Var(Δ<sub>*j*</sub><sup>clr</sup>) | Var(Δ<sub>*j*</sub><sup>adj</sup>) | Var(Δ<sub>*j*</sub><sup>clr</sup>) |
|---|---|---|---|---|---|---|
| HIGH | 10 | 0.76 | 0.55 | 0.78 | 0.90 | 0.74 |
|  | 20 | 0.82 | 0.62 | 0.80 | 0.94 | 0.82 |
|  | 40 | 0.91 | 0.78 | 0.87 | 0.97 | 1.04 |
| MED | 10 | 0.26 | 0.18 | 0.92 | 0.83 | 0.76 |
|  | 20 | 0.30 | 0.21 | 0.92 | 0.92 | 0.86 |
|  | 40 | 0.34 | 0.28 | 0.94 | 0.96 | 0.93 |
| LOW | 10 | 0.04 | 0.03 | 0.99 | 0.79 | 0.78 |
|  | 20 | 0.05 | 0.04 | 0.99 | 0.89 | 0.88 |
|  | 40 | 0.06 | 0.05 | 0.99 | 0.93 | 0.93 |
| null | all | 0.05 | 0.04 | 0.99 | 1.03 | 1.03 |

**Table S4:** Decision rules on identical posteriors, pooled over settings and replicates. TPR = TP/(TP + FN) is the fraction of perturbed features declared, FPR = FP/(FP + TN) the fraction of null features declared, and FDR = FP/(TP + FP) the fraction of declared features that are null.

| *n* | rule | TP | FP | FN | TPR | FPR | FDR |
|---|---|---|---|---|---|---|---|
| 10 | lfsr ≤ 0.025 (95% interval excludes 0) | 675 | 476 | 25 | 0.964 | 0.0206 | 0.414 |
|  | lfsr ≤ 0.01 | 660 | 128 | 40 | 0.943 | 0.0055 | 0.162 |
|  | lfsr ≤ 0.001 | 635 | 5 | 65 | 0.907 | 0.0002 | 0.008 |
| 20 | lfsr ≤ 0.025 (95% interval excludes 0) | 694 | 712 | 6 | 0.991 | 0.0303 | 0.506 |
|  | lfsr ≤ 0.01 | 683 | 220 | 17 | 0.976 | 0.0094 | 0.244 |
|  | lfsr ≤ 0.001 | 672 | 8 | 28 | 0.960 | 0.0003 | 0.012 |
| 40 | lfsr ≤ 0.025 (95% interval excludes 0) | 696 | 988 | 4 | 0.994 | 0.0404 | 0.587 |
|  | lfsr ≤ 0.01 | 692 | 374 | 8 | 0.989 | 0.0153 | 0.351 |
|  | lfsr ≤ 0.001 | 687 | 36 | 13 | 0.981 | 0.0015 | 0.050 |

**Table S5:**
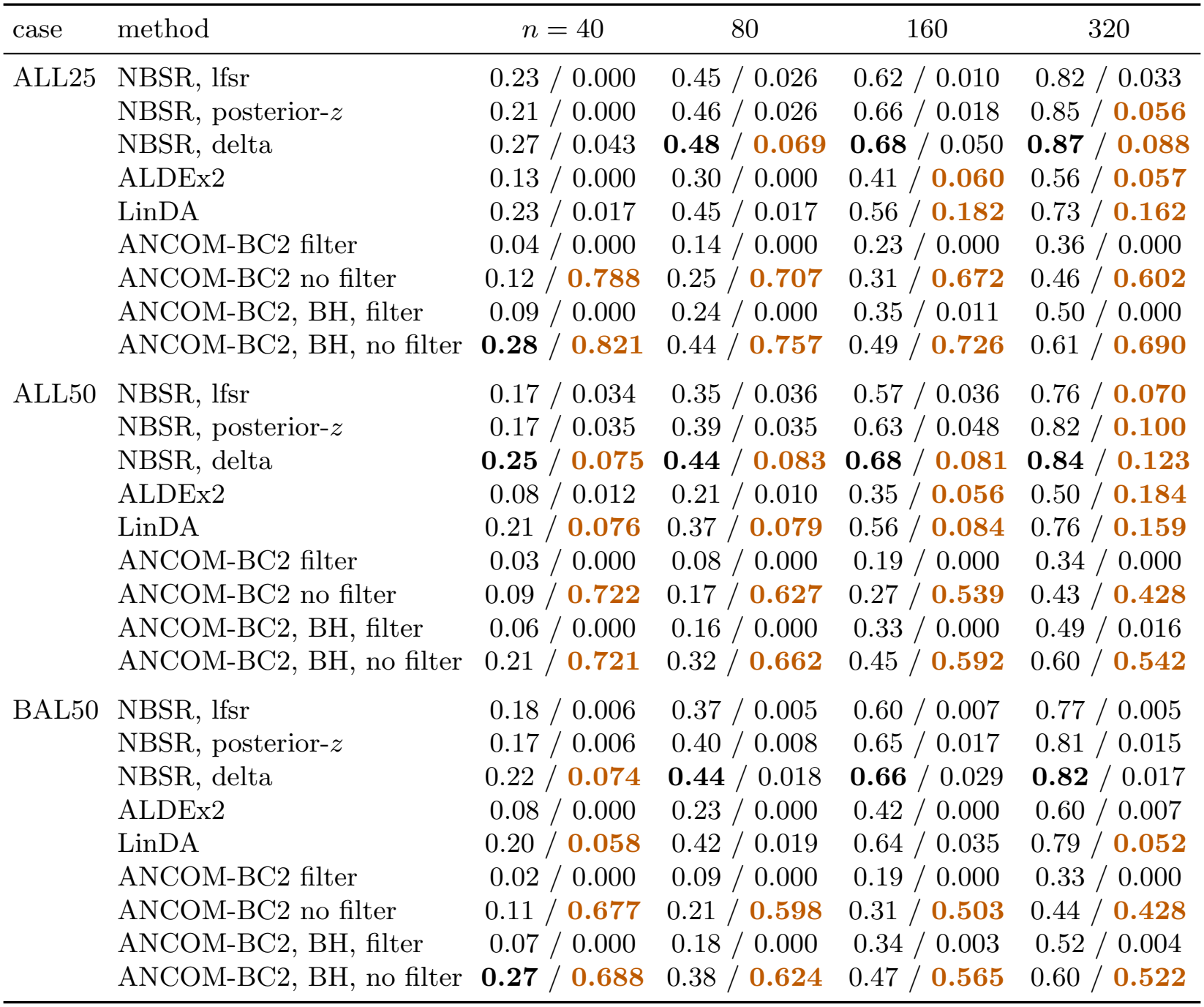
Microbiome benchmark with NBSR’s base dispersion model: power / FDR over 20 replicates at each method’s stated rule, by samples per group. ANCOM-BC2 rows are at its default Holm adjustment, with and without its sensitivity filter; the “BH” rows are a separate fit of ANCOM-BC2 with Benjamini–Hochberg, the adjustment the other methods use (Appendix D). Orange marks FDR above 0.05; bold marks the highest power in each case at each sample size.

| case | method | *n* = 40 | 80 | 160 | 320 |
|---|---|---|---|---|---|
| ALL25 | NBSR, lfsr | 0.23 / 0.000 | 0.45 / 0.026 | 0.62 / 0.010 | 0.82 / 0.033 |
|  | NBSR, posterior-*z* | 0.21 / 0.000 | 0.46 / 0.026 | 0.66 / 0.018 | 0.85 / **0.056** |
|  | NBSR, delta | 0.27 / 0.043 | **0.48** / **0.069** | **0.68** / 0.050 | **0.87** / **0.088** |
|  | ALDEx2 | 0.13 / 0.000 | 0.30 / 0.000 | 0.41 / **0.060** | 0.56 / **0.057** |
|  | LinDA | 0.23 / 0.017 | 0.45 / 0.017 | 0.56 / **0.182** | 0.73 / **0.162** |
|  | ANCOM-BC2 filter | 0.04 / 0.000 | 0.14 / 0.000 | 0.23 / 0.000 | 0.36 / 0.000 |
|  | ANCOM-BC2 no filter | 0.12 / **0.788** | 0.25 / **0.707** | 0.31 / **0.672** | 0.46 / **0.602** |
|  | ANCOM-BC2, BH, filter | 0.09 / 0.000 | 0.24 / 0.000 | 0.35 / 0.011 | 0.50 / 0.000 |
|  | ANCOM-BC2, BH, no filter | **0.28** / **0.821** | 0.44 / **0.757** | 0.49 / **0.726** | 0.61 / **0.690** |
| ALL50 | NBSR, lfsr | 0.17 / 0.034 | 0.35 / 0.036 | 0.57 / 0.036 | 0.76 / **0.070** |
|  | NBSR, posterior-*z* | 0.17 / 0.035 | 0.39 / 0.035 | 0.63 / 0.048 | 0.82 / **0.100** |
|  | NBSR, delta | **0.25** / **0.075** | **0.44** / **0.083** | **0.68** / **0.081** | **0.84** / **0.123** |
|  | ALDEx2 | 0.08 / 0.012 | 0.21 / 0.010 | 0.35 / **0.056** | 0.50 / **0.184** |
|  | LinDA | 0.21 / **0.076** | 0.37 / **0.079** | 0.56 / **0.084** | 0.76 / **0.159** |
|  | ANCOM-BC2 filter | 0.03 / 0.000 | 0.08 / 0.000 | 0.19 / 0.000 | 0.34 / 0.000 |
|  | ANCOM-BC2 no filter | 0.09 / **0.722** | 0.17 / **0.627** | 0.27 / **0.539** | 0.43 / **0.428** |
|  | ANCOM-BC2, BH, filter | 0.06 / 0.000 | 0.16 / 0.000 | 0.33 / 0.000 | 0.49 / 0.016 |
|  | ANCOM-BC2, BH, no filter | 0.21 / **0.721** | 0.32 / **0.662** | 0.45 / **0.592** | 0.60 / **0.542** |
| BAL50 | NBSR, lfsr | 0.18 / 0.006 | 0.37 / 0.005 | 0.60 / 0.007 | 0.77 / 0.005 |
|  | NBSR, posterior-*z* | 0.17 / 0.006 | 0.40 / 0.008 | 0.65 / 0.017 | 0.81 / 0.015 |
|  | NBSR, delta | 0.22 / **0.074** | **0.44** / 0.018 | **0.66** / 0.029 | **0.82** / 0.017 |
|  | ALDEx2 | 0.08 / 0.000 | 0.23 / 0.000 | 0.42 / 0.000 | 0.60 / 0.007 |
|  | LinDA | 0.20 / **0.058** | 0.42 / 0.019 | 0.64 / 0.035 | 0.79 / **0.052** |
|  | ANCOM-BC2 filter | 0.02 / 0.000 | 0.09 / 0.000 | 0.19 / 0.000 | 0.33 / 0.000 |
|  | ANCOM-BC2 no filter | 0.11 / **0.677** | 0.21 / **0.598** | 0.31 / **0.503** | 0.44 / **0.428** |
|  | ANCOM-BC2, BH, filter | 0.07 / 0.000 | 0.18 / 0.000 | 0.34 / 0.003 | 0.52 / 0.004 |
|  | ANCOM-BC2, BH, no filter | **0.27** / **0.688** | 0.38 / **0.624** | 0.47 / **0.565** | 0.60 / **0.522** |

**Table S6:**
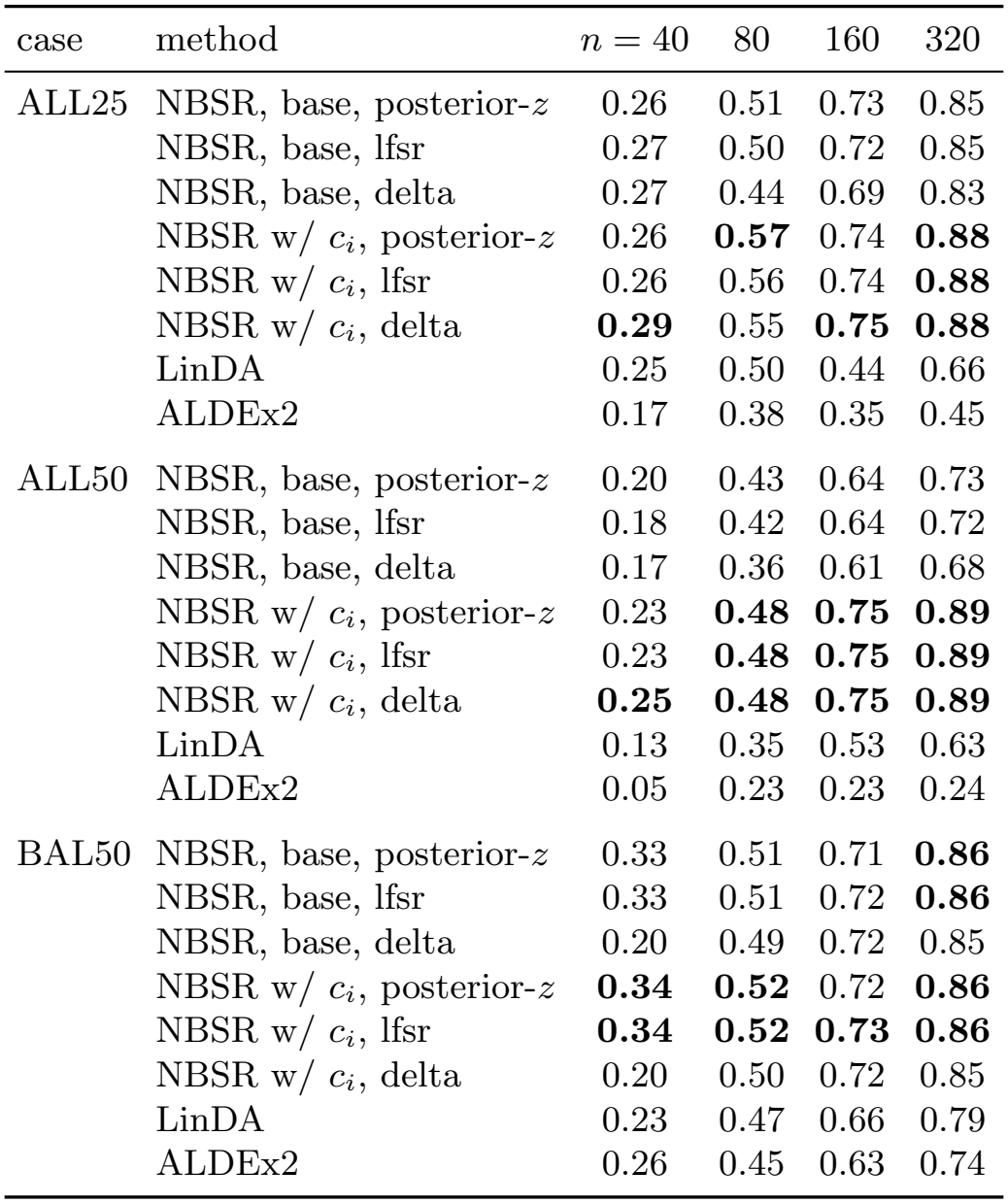
Microbiome benchmark: power at a realised FDR of 0.05, pooled over 20 replicates, for NBSR with the base dispersion model and with the per-sample offsets *c*_*i*_ of (4), and for the published methods ordered by their own test statistics; genera a method did not test are never called. ANCOM-BC2 is omitted because the ordering by its *p*-values, which its sensitivity filter does not change, does not reach a realised FDR of 0.05 beyond a few genera. Bold marks the highest power in each case at each sample size.

| case | method | *n* = 40 | 80 | 160 | 320 |
|---|---|---|---|---|---|
| ALL25 | NBSR, base, posterior-*z* | 0.26 | 0.51 | 0.73 | 0.85 |
|  | NBSR, base, lfsr | 0.27 | 0.50 | 0.72 | 0.85 |
|  | NBSR, base, delta | 0.27 | 0.44 | 0.69 | 0.83 |
|  | NBSR w/ *c<sub>i</sub>*, posterior-*z* | 0.26 | **0.57** | 0.74 | **0.88** |
|  | NBSR w/ *c<sub>i</sub>*, lfsr | 0.26 | 0.56 | 0.74 | **0.88** |
|  | NBSR w/ *c<sub>i</sub>*, delta | **0.29** | 0.55 | **0.75** | **0.88** |
|  | LinDA | 0.25 | 0.50 | 0.44 | 0.66 |
|  | ALDEx2 | 0.17 | 0.38 | 0.35 | 0.45 |
| ALL50 | NBSR, base, posterior-*z* | 0.20 | 0.43 | 0.64 | 0.73 |
|  | NBSR, base, lfsr | 0.18 | 0.42 | 0.64 | 0.72 |
|  | NBSR, base, delta | 0.17 | 0.36 | 0.61 | 0.68 |
|  | NBSR w/ *c<sub>i</sub>*, posterior-*z* | 0.23 | **0.48** | **0.75** | **0.89** |
|  | NBSR w/ *c<sub>i</sub>*, lfsr | 0.23 | **0.48** | **0.75** | **0.89** |
|  | NBSR w/ *c<sub>i</sub>*, delta | **0.25** | **0.48** | **0.75** | **0.89** |
|  | LinDA | 0.13 | 0.35 | 0.53 | 0.63 |
|  | ALDEx2 | 0.05 | 0.23 | 0.23 | 0.24 |
| BAL50 | NBSR, base, posterior-*z* | 0.33 | 0.51 | 0.71 | **0.86** |
|  | NBSR, base, lfsr | 0.33 | 0.51 | 0.72 | **0.86** |
|  | NBSR, base, delta | 0.20 | 0.49 | 0.72 | 0.85 |
|  | NBSR w/ *c<sub>i</sub>*, posterior-*z* | **0.34** | **0.52** | 0.72 | **0.86** |
|  | NBSR w/ *c<sub>i</sub>*, lfsr | **0.34** | **0.52** | **0.73** | **0.86** |
|  | NBSR w/ *c<sub>i</sub>*, delta | 0.20 | 0.50 | 0.72 | 0.85 |
|  | LinDA | 0.23 | 0.47 | 0.66 | 0.79 |
|  | ALDEx2 | 0.26 | 0.45 | 0.63 | 0.74 |

**Table S7:**
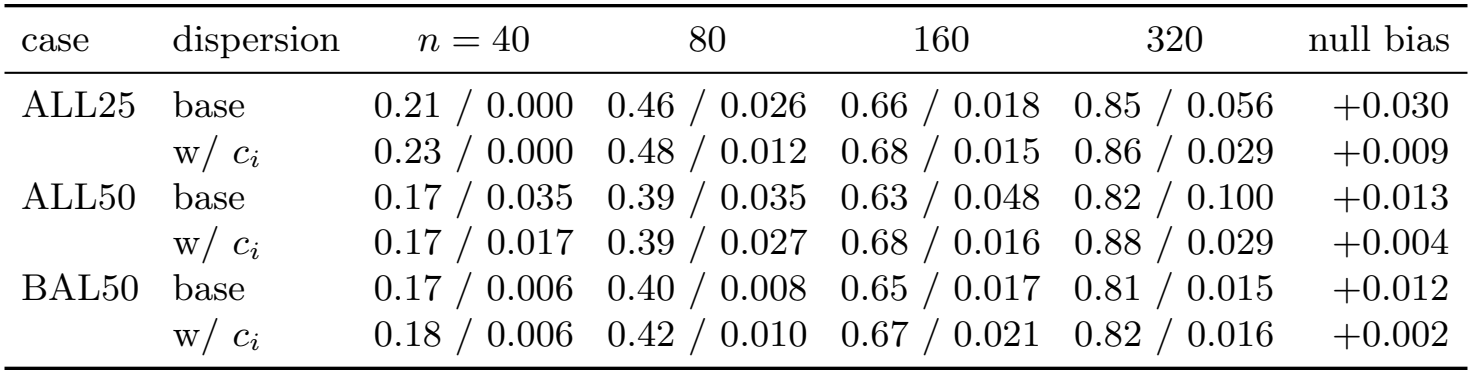
Dispersion models with and without the per-sample offsets *c*_*i*_ on the microbiome benchmark, 20 replicates, all genera. Power / FDR at the posterior-*z* Wald rule with Benjamini–Hochberg at 0.05; the last column is the mean bias of the null estimates at *n* = 320. Laplace fits, prior 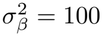 on the intercept row and 1 on the treatment row; sample offsets *c*_*i*_ ~ *N* (0, 2).

**Table S8:** Label-permutation null on two case-control studies: mean false positives per replicate (in brackets, the percentage of the 50 permutations with any call) and, in the last column, the fraction of raw *p*-values below 0.05 pooled over studies and *n*, taken before any adjustment or sensitivity filter; orange marks values above 0.05. ^*a*^ANCOM-BC2 tests 87–125 of the genera, the others 166–256. ^*b*^Zero-tolerant size-factor estimator.

|  | Baxter (CRC) |  |  | Schubert (CDI) |  |  | raw *p* |
| method | *n* = 20 | 40 | 80 | *n* = 20 | 40 | 80 | < 0.05 |
|---|---|---|---|---|---|---|---|
| NBSR | 0.0 (2) | 0.0 (2) | 0.0 (2) | 0.0 (4) | 0.0 (0) | 0.0 (2) | 0.017 |
| LinDA | 0.1 (4) | 0.1 (2) | 0.1 (6) | 0.1 (4) | 0.0 (0) | 0.1 (8) | 0.035 |
| ALDEx2 | 0.0 (0) | 0.0 (2) | 0.0 (2) | 0.0 (0) | 0.0 (0) | 0.0 (0) | 0.006 |
| ANCOM-BC2<sup>*a*</sup> | 0.0 (4) | 0.0 (0) | 0.0 (0) | 0.0 (4) | 0.0 (0) | 0.0 (0) | **0.322** |
| DESeq2<sup>*b*</sup> | 1.2 (50) | 1.1 (52) | 0.8 (42) | 0.5 (34) | 0.5 (40) | 0.3 (24) | 0.043 |
| edgeR QLF | 16.0 (100) | 28.4 (100) | 42.6 (100) | 11.0 (100) | 23.8 (100) | 36.7 (100) | **0.238** |
| edgeR LRT | 1.8 (56) | 1.9 (64) | 3.2 (94) | 2.3 (80) | 2.8 (72) | 3.2 (86) | **0.158** |

**Figure S1:**
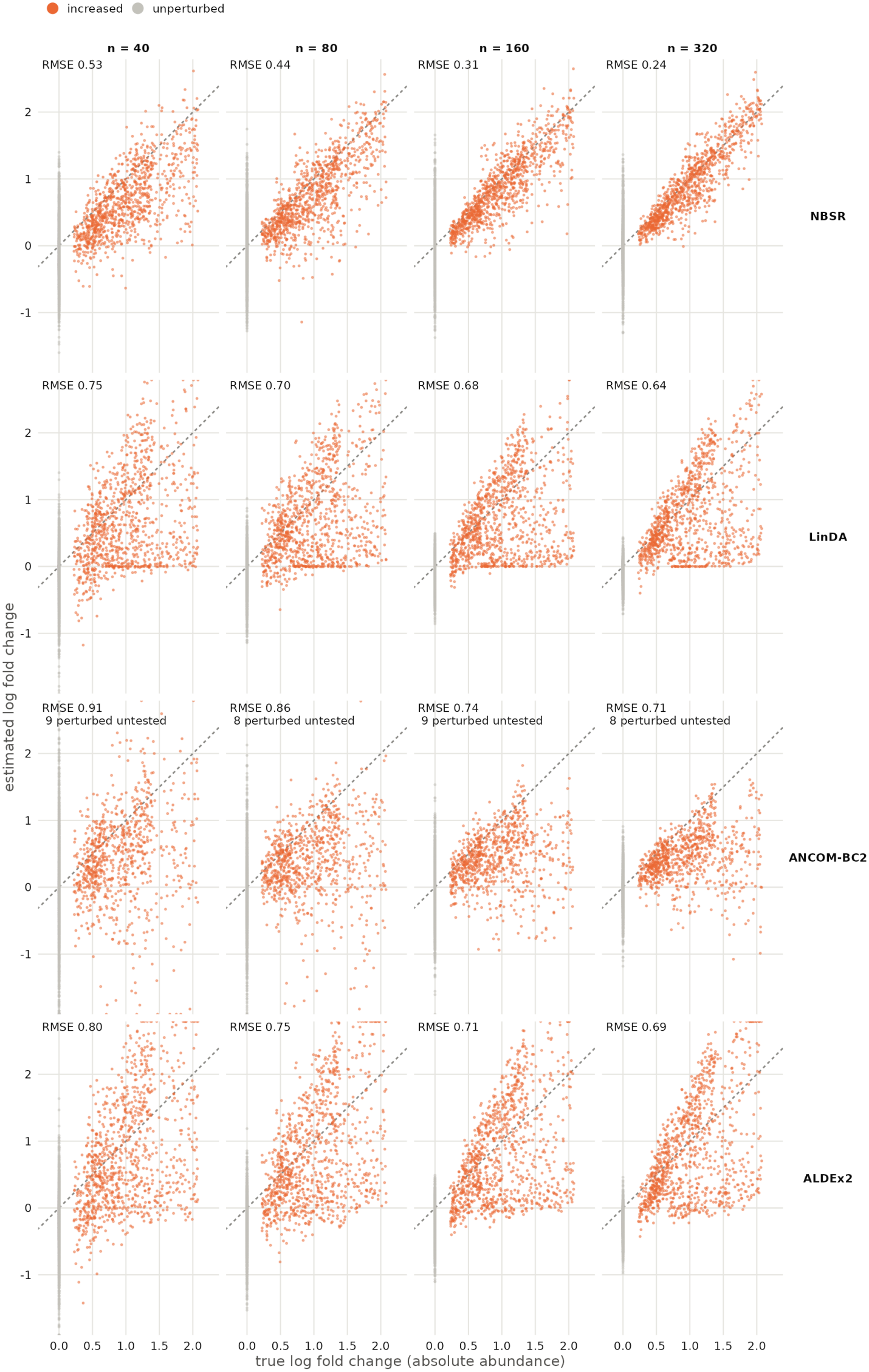
Estimated against true log fold change on the microbiome benchmark, ALL50 (50 genera increased): every genus of the 20 replicates, by sample size (columns) and method (rows), with the identity dashed.

**Figure S2:**
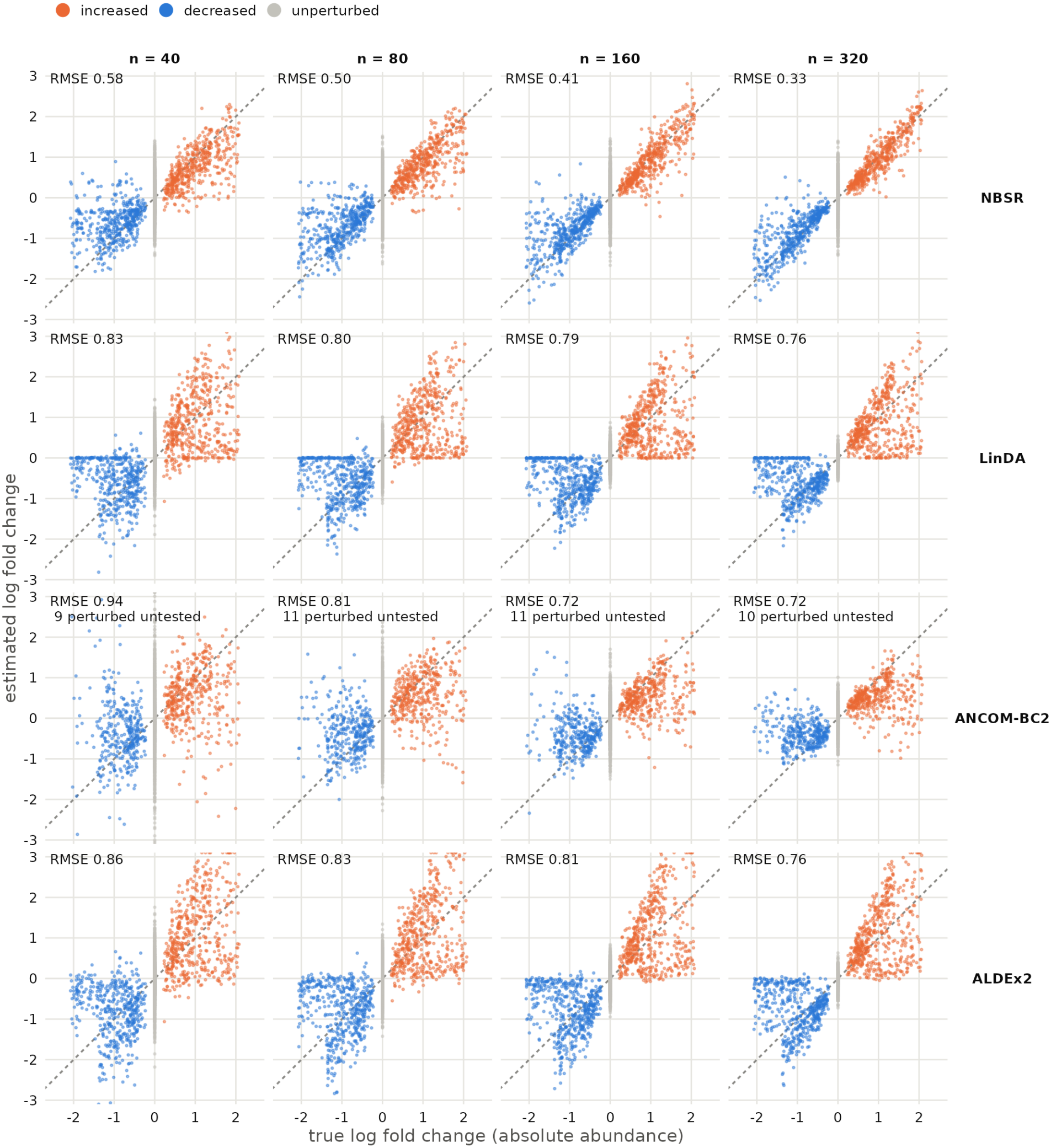
Estimated against true log fold change on the microbiome benchmark, BAL50 (25 genera increased and 25 decreased), as in Figure S1.

